# Development of a direct-ink-write bioelectronic fabrication platform enabling high-fidelity cortical recordings from human patients

**DOI:** 10.64898/2026.12.08.772393

**Authors:** Spencer R. Averbeck, Raghav Garg, Zhengjia Wang, Royce Dong, Daryl Hurwitz, Carlos Aguila, Jakob Michiels, Shravan Pradeep, Douglas J. Jerolmack, Erin Conrad, Andrew G. Richardson, Han-chiao Isaac Chen, Denise Oswalt, Michael S. Beauchamp, Flavia Vitale

**Affiliations:** Department of Bioengineering, University of Pennsylvania, Philadelphia, Pennsylvania – 19104, USA; Center for Neuroengineering and Therapeutics, University of Pennsylvania, Philadelphia, Pennsylvania – 19104, USA; Department of Neurology, University of Pennsylvania, Philadelphia, Pennsylvania – 19104, USA; Department of Neurosurgery, University of Pennsylvania, Philadelphia, Pennsylvania – 19104, USA; Department of Robotics, University of Pennsylvania, Philadelphia, Pennsylvania – 19104, USA; Department of Earth and Environmental Science University of Pennsylvania, Philadelphia, Pennsylvania – 19104, USA; Department of Mechanical Engineering and Applied Mechanics University of Pennsylvania, Philadelphia, Pennsylvania – 19104, USA; Department of Physical Medicine and Rehabilitation, University of Pennsylvania, Philadelphia, Pennsylvania – 19104, USA; Center for Neurotrauma, Neurodegeneration, and Restoration, Corporal Michael J. Crescenz Veterans Affairs Medical Center, Philadelphia, Pennsylvania – 19104, USA

## Abstract

Electrocorticography (ECoG) enables real-time mapping of brain activity and underpins both clinical neurosurgery and emerging brain-computer interface technologies. However, conventional clinical ECoG arrays are typically assembled manually using hand-soldered components with rigid backings and millimeter-scale contact spacing – limiting spatial resolution, cortical conformity, and scalability. High-density research arrays address some of these limitations but often rely on cleanroom microfabrication processes that are costly, slow, and difficult to customize. Together, these fabrication strategies are constrained by slow, resource-intensive manufacturing workflows that limit rapid iteration, increase cost, and restrict the scalable deployment of high-performance cortical interfaces across research and clinical settings. Here, we developed a cleanroom-free direct-ink-write printing platform that enables rapid, low-cost, and customizable fabrication of high-density bioelectronic interfaces, accelerating design iteration and enabling scalable device development. The platform integrates printable polyimide substrates, conductive titanium carbide MXene traces, and elastomeric PDMS encapsulation within a fully printed, end-to-end fabrication workflow, enabling multilayer devices with feature sizes below 250 micrometers and full device fabrication in under 8 hours. Printed electrodes exhibited low impedance and high charge injection capacities across electrode contacts ranging from 2 millimeters to 350 micrometers, with electrochemical performance preserved after clinical autoclave sterilization. *In vivo* validation in rodents demonstrated noise-free cortical recordings, spatially localized sensory responses, and effective cortical stimulation that evoked graded hindlimb movements. Extending validation to a clinical setting, a 126-channel printed µECoG array was intraoperatively deployed in human patients undergoing epilepsy surgeries. The conformal device recorded spontaneous epileptiform activity, stimulus-evoked high-gamma responses to speech, and state-dependent shifts in neural frequency bands during emergence from anesthesia. These results establish direct-ink-write printing as a scalable platform that could broaden access to high-resolution physiological mapping and accelerate the translation of next-generation diagnostic and therapeutic bioelectronic technologies.

## INTRODUCTION

Neuroelectronic interfaces are rapidly reshaping the landscape of both clinical medicine and neuroscience by improving our ability to record from and interact with the nervous system, with growing implications for clinical diagnostics, treatment, rehabilitation, and research.^1–4^ In clinical settings, invasive neural interfaces are used for intraoperative functional mapping and localization of epileptogenic and seizure onset zones and tumor boundaries. In neuroscience research, they are used for studying cortical circuits underlying brain function and behavior, identifying neural biomarkers of psychiatric disorders, and for high-bandwidth brain-computer interfaces (BCIs).^2,5–11^ Invasive neuroelectronics are foundational tools in basic neuroscience studies and preclinical testing of emerging neurotechnologies, supporting functional, safety, and translational evaluation of neural interfaces in relevant models. Among these interfaces, electrocorticography (ECoG) arrays enable direct recording of neural activity from the cortical surface and are widely used in neurosurgery and neuroscience research. Yet, conventional clinical ECoG arrays typically rely on low-channel-count, hand-soldered, semi-rigid architectures, which remain fundamentally limited in spatial resolution, mechanical conformity, and contact miniaturization. Furthermore, the limited customizability of conventional ECoG arrays restricts the ability to tailor electrode geometries and layouts to specific anatomical and application-specific requirements. These limitations hinder both the fidelity of neural recordings and the potential for next-generation diagnostics and closed-loop neuromodulation.

Cleanroom microfabrication has enabled the development of high-density thin-film neuroelectronics with vastly improved spatial sampling, feature resolution, flexibility, and enhanced cortical conformability.^3,12–17^ These fabrication advances have addressed key limitations of clinical ECoG grids, which are typically fabricated through low-throughput, semi-manual assembly processes and remain constrained to coarse, millimeter-scale contact spacing and semi-rigid form factors.^18–20^ As a result, microfabricated microECoG arrays have emerged as a powerful platform for high-resolution neural interfacing, often achieving dense channel counts over spatially localized cortical regions.^13,21–23^ However, conventional microfabrication relies on complex, time- and resource-intensive processing steps and highly specialized equipment, resulting in high fabrication costs and limited capacity for rapid design iteration. ^24,25^ Moreover, the reliance on energy-intensive, subtractive fabrication processes introduces a substantial environmental and material footprint, raising growing concerns about the current sustainability of conventional microfabrication as bioelectronic technologies scale towards widespread deployment.^25–28^ With the rapid growth of neuroelectronic technologies and their diverse use cases, there is a critical unmet need for scalable, cost-effective, accessible, and sustainable manufacturing strategies that retain key performance characteristics, such as resolution and conformability, while enabling faster design iteration.

Liquid-phase processing and fabrication methods, such as screen, inkjet, and aerosol jet printing, as well as coating-based methods, have emerged as promising solutions to complement or totally replace cleanroom microfabrication of neuroelectronics.^29–40^ Direct-ink-writing (DIW), in particular, allows programmable, layer-by-layer deposition of diverse materials with precise control over device geometry, layer alignment, architecture, and composition^41–43^ and has been used for fabricating conductive traces, soft sensors, and hybrid electronic systems, often in combination with conventional microfabrication or assembly techniques.^44–47^ However, DIW approaches have rarely achieved fully printed, multilayer bioelectronic systems in which the substrate, conductive elements, and encapsulation layers are all defined and printed within a single continuous fabrication workflow.^48,49^ Furthermore, many prior DIW fabrication approaches have produced only partially printed bioelectronic structures, relying on prefabricated substrates or encapsulation layers, manual assembly, or extensive post-processing to achieve fully functional systems.^49–51^

Different types of inks have been explored for DIW printing, including PEDOT:PSS,^48–50^ carbon-based composites,^52^ and metal nanoparticle suspensions.^51^ However, these materials suffer from trade-offs in conductivity, printability, or biocompatibility. PEDOT:PSS inks often require additives or post-processing to achieve sufficient conductivity and can delaminate under mechanical stress.^48,49^ Carbon-based inks, while biocompatible, generally exhibit limited impedance and charge injection capacity characteristics, while metal inks often demand high-temperature sintering, which is incompatible with common polymeric substrates used in neuroelectronics.^52^ Together, these material and fabrication constraints highlight key barriers that must be addressed to fully realize the potential of DIW for high-performance, implantable neuroelectronic systems.

Ti_3_C_2_T*_x_* MXene inks offer a compelling alternative due to the excellent conductivity and volumetric capacitance,^53,54^ solution-processability at room temperature,^55,56^ and well-established biocompatibility.^17,57–61^ These aqueous, additive-free inks are composed of 2D Ti_3_C_2_T*_x_* MXene flakes dispersed in deionized water. Ti_3_C_2_T*_x_* MXene inks have already been successfully integrated into wearable cardiac (ECG),^38^ muscle (EMG),^62,63^ and brain (EEG) sensors,^64,65^ as well as invasive micro-electrocorticography (microECoG), multimodal optrodes,^40,66^ and microfiber electrodes for neural recording, stimulation, and biosensing applications.^17,40,67^ While these devices have effectively established Ti_3_C_2_T*_x_* MXene as a safe, functional, and scalable material solution for high-resolution, multimodal bioelectronic interfaces, in all these examples the manufacturing process relied on cleanroom fabrication or manual ink deposition, followed by separate encapsulation and connection steps.

In this work, we present a versatile DIW-based fabrication platform for the end-to-end development of rapidly prototypable, customizable neuroelectronic interfaces for high-resolution neural recording and stimulation across multiple spatial scales and different species, from animals to humans. This platform integrates a printable, transparent, low-cure-temperature polyimide substrate and encapsulation layer, highly conductive Ti_3_C_2_T*_x_* MXene electrical traces, and a soft elastomeric PDMS support layer, all fully printed with microscale fidelity over arbitrarily large or small surface areas, with a complete device fabricated and ready to deploy in the operating room in under 8 hours. In developing this end-to-end fabrication platform, we first optimized the ink formulation and printing parameters of the conductive MXene ink and systematically characterized the hydrophilic interaction of the ink on several commonly used substrates. We then conducted comprehensive benchtop electrochemical measurements on printed devices made with electrode contacts ranging from 2 mm down to 350 µm to characterize and benchmark charge transfer and impedance properties. To validate feasibility for *in vivo* applications, we demonstrated low-noise surface recordings, spatially localized sensory-evoked responses, and cortical stimulation of motor cortex in rodents that reliably evoked graded hindlimb movement. Finally, we designed a 126-channel micro-ECoG array and deployed it intraoperatively in three human patients undergoing resective epilepsy surgeries. The devices conformed to the patients’ cortical surfaces and collectively captured passive broadband cortical activity, spontaneous and spatially focal epileptiform discharges, stimulus-evoked high-gamma auditory responses to speech, and state-dependent spectral shifts observed during emergence from anesthesia. Taken together, this work couples material innovation with direct-write design freedom to establish a cleanroom-free, rapidly configurable fabrication paradigm for scalable high-density fully printed neural and physiological interfaces. By enabling design-fabrication-deployment cycles on the timescale of days rather than weeks, this platform fundamentally shifts how bioelectronic devices can be developed, tested, and translated across research and clinical settings.

## RESULTS

### DIW fabrication workflow and device architecture

The MXene-based DIW fabrication process enables rapid prototyping, characterization, sterilization, and deployment of electrode arrays of arbitrary size and geometry in less than one week from the initial design to *in vivo* deployment (**Figure 1A**). The base process consists of five printing steps (**Figure 1B**): first, two layers of a low-curing temperature polyimide (PI) are raster-printed onto a clear glass carrier base through a blunt needle to create the flexible substrate (∼7.5 µm thick), followed by 30-minute curing at room temperature and then at 150 ℃ for 1 hour. Second, a conductive layer of aqueous Ti_3_C_2_T*_x_* MXene ink (thickness: 2.5 µm ± 1.2 µm) is printed with a 32-gauge needle, defining the electrode contacts and interconnect traces. After drying the printed Ti_3_C_2_T*_x_* layer at room temperature for 15 minutes, a silver ink layer (thickness: 12.5 µm ± 1.2 µm) is then selectively printed at the distal region of the conductive Ti_3_C_2_T*_x_* traces to support electrical connection to a flex-printed circuit board (PCB), as well as to prevent cracking at these high-stress connection points. A top PI layer is then printed to selectively passivate the conductive traces while keeping the electrode contacts and backend connection exposed. Finally, after the top PI is cured, a layer of PDMS (thickness: 138 µm ± 2.2 µm) is printed with a 30-gauge needle to reinforce the device, improve mechanical robustness, and mitigate the risk of cracking in the Ti_3_C_2_T*_x_* traces from residual stresses and wrinkling of the PI layers (**Figure 1C**). This entire fabrication process can be completed within 8 hours, for any device geometry.

**Figure 1.**
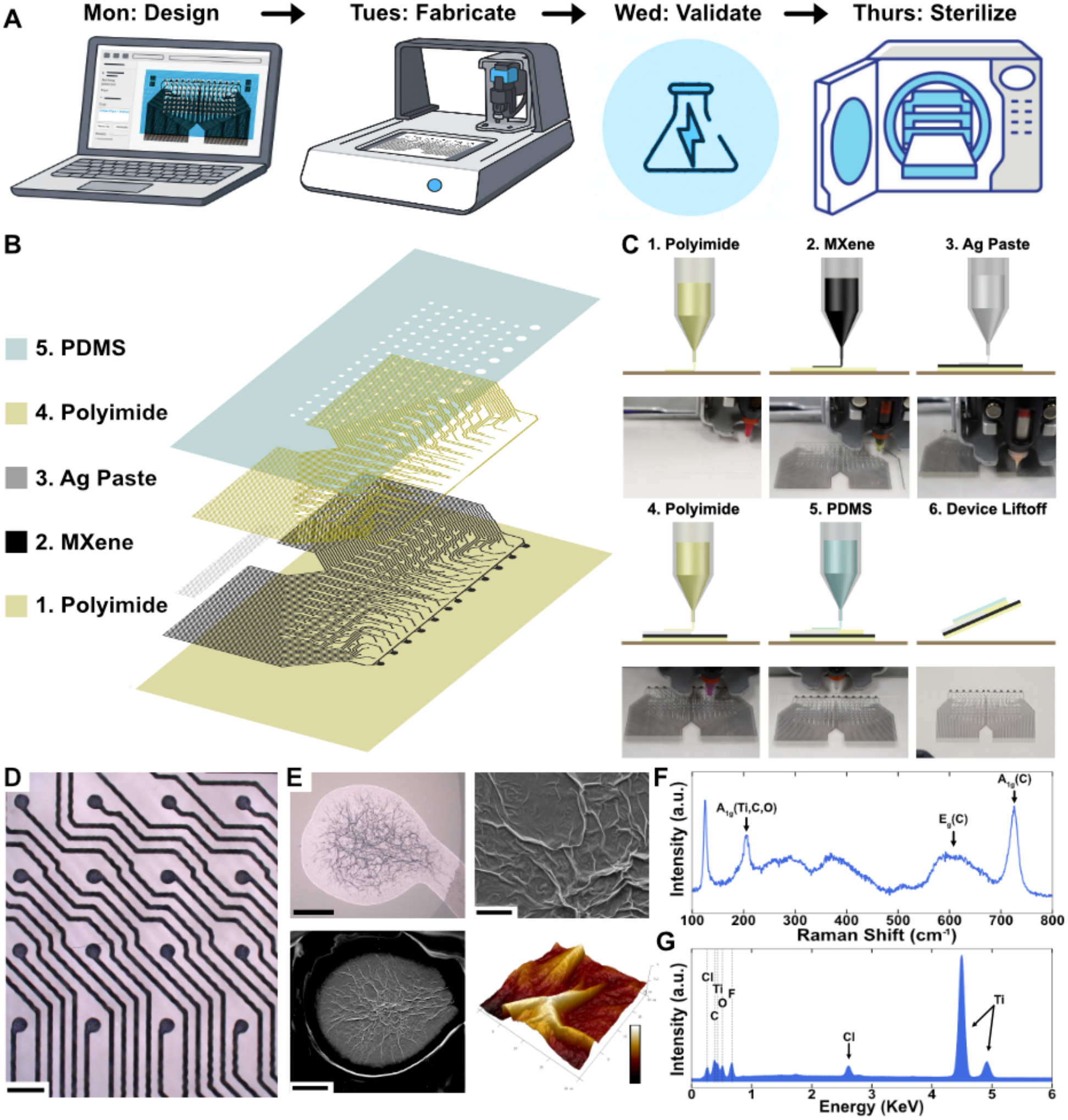
**Fully DIW-printed Ti_3_C_2_T*_x_* MXene bioelectronic fabrication platform**. **(A)** Process flow and timeline from DIW fabrication to *in vivo* deployment. **(B)** Schematic of the multilayer, multi-material device layout shown for a representative 126 array design. **(C)** *Top:* Schematic overview of each sequential printing layer. *Bottom:* Corresponding photographs of the DIW printhead depositing each material onto a glass-sheet carrier substrate. **(D)** Zoomed-in optical image of a finished printed array of electrode contacts (500 µm diameter). Scale bar: 1.2 mm. **(E)** *Top Left:* Optical image of a single electrode contact. Scale bar: 100 µm. *Top Right:* SEM image showing the rough surface topography. Scale bar: 10 µm. *Bottom Left:* SEM image of the full contact footprint. Scale bar: 100 µm. *Bottom Right:* 3D AFM reconstruction of the electrode surface. **(F)** Raman spectra of a printed Ti_3_C_2_T*_x_* MXene electrode contact, with arrows marking the characteristic A_1g_ in-plane and E_g_ out-of-plane peaks. **(G)**EDX spectra of a printed Ti_3_C_2_T*_x_* MXene electrode contact, highlighting dominant peaks corresponding to Ti, C, and O-groups.

For devices printed with a 32-gauge needle and Ti_3_C_2_T*_x_* concentration of 42 mg mL^−1^, the completed arrays feature conductive Ti_3_C_2_T*_x_* MXene traces with average width of 219.2 ± 17.6 µm (n = 44 traces), circular electrodes with minimum diameter of 354.2 µm ± 44.7 µm (n = 38 electrodes) and center-to-center contact distance as small as 500 µm in both directions, enabling high spatial resolution across a large (∼150 cm^2^) and fully customizable device area (**Figure 1D**). These features can be readily adapted to a wide range of device layouts, from single-device prints to high-throughput fabrication of multiple devices on a single substrate, while multilayer routing strategies allow channel density to be increased without increasing the device footprint (**Figure S1**). Scanning electron microscopy (SEM) and atomic force microscopy (AFM) revealed a roughened surface morphology at the Ti_3_C_2_T*_x_* contact sites resulting from the overlapping flakes after solvent evaporation. The root-mean-square (RMS) surface roughness of the contact sites is 246.2 ± 73.1 nm (**Figure 1E**). Raman spectroscopy confirmed the quality and integrity of the printed conductive Ti_3_C_2_T*_x_* MXene with prominent in-plane (E_g_) and out-of-plane (A_1g_) peaks, while energy-dispersive X-ray spectroscopy (EDX) identified strong titanium (Ti) and carbon (C) peaks with minimal oxidation (Ti: 43.9 %, O: 8.25 %), comparable to freshly synthesized Ti_3_C_2_T*_x_* (**Figure 1F,G**).^68^

### Optimization of DIW printing parameters for high-fidelity MXene traces

The performance and resolution of DIW-printed microelectrodes are highly dependent on the rheological and electrical properties of the ink, as well as the process parameters governing extrusion and deposition.^69^ To establish a robust printing protocol for fully DIW-printed electrodes, we systematically optimized Ti_3_C_2_T*_x_* MXene ink formulations and key printing parameters across multiple concentrations and process conditions. We additionally assessed the ink-substrate hydrophilicity interaction to characterize ink spreading behavior and its influence on minimum feature size.

Ti_3_C_2_T*_x_* inks at three concentrations (35 mg mL^−1^, 40 mg mL^−1^, and 42 mg mL^−1^) were used to determine the optimal concentration of Ti_3_C_2_T*_x_* MXene ink for the DIW printing protocol. Inks below 35 mg mL^−1^ exhibited insufficient viscosity for stable extrusion, causing the ink to flow uncontrollably or drip from the nozzle. Rheological measurements of the three chosen Ti_3_C_2_T*_x_* inks revealed the characteristic shear-thinning behavior of a suspension (**Figure 2A**). Dynamic oscillatory tests showed dominant elastic behavior at low strain amplitudes (G′ > G″), followed by a crossover to viscous behavior (G′ < G″) past a critical yield strain ( > 40 %; **Figure 2B**). Broadly, the rheological profiles of the three concentrations were very similar, with all inks exhibiting shear-thinning behavior and a well-defined yield transition, which is ideal for stable DIW extrusion.

**Figure 2.**
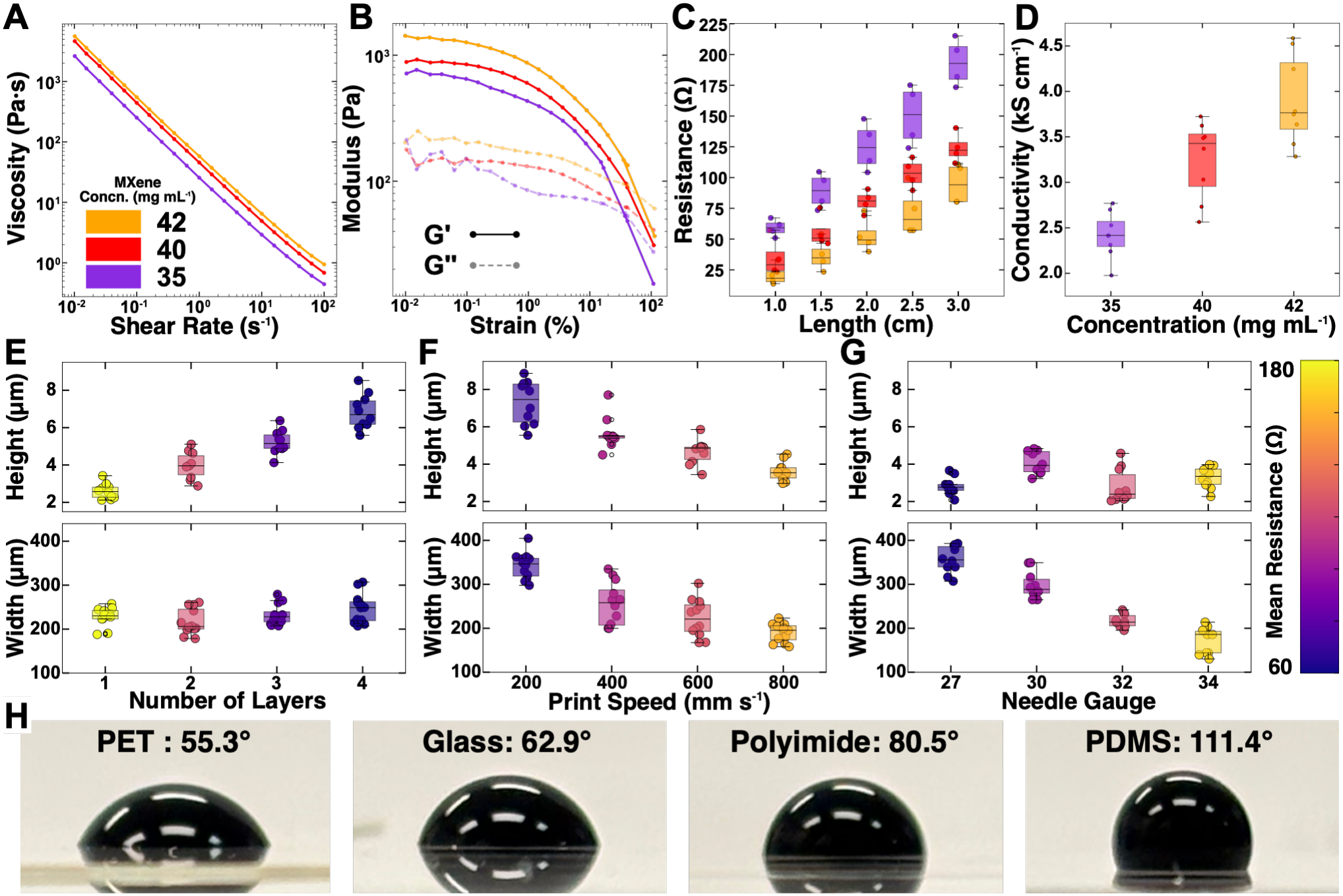
Optimization of DIW process parameters. **(A)** Viscosity of Ti_3_C_2_T*_x_* inks at varying concentrations (35 - 42 mg mL^−1^). **(B)** Storage (G′) and loss moduli (G′′) at varying Ti_3_C_2_T*_x_* ink concentrations. **(C)** Resistance Vs. length at varying Ti_3_C_2_T*_x_* ink concentrations. **(D)** Conductivity at varying Ti_3_C_2_T*_x_* ink concentrations. **(E)** *Top:* Trace height Vs. number of layers printed sequentially. *Bottom:* Trace width Vs. number of layers printed sequentially. **(F)** *Top:* Trace height Vs. printhead speed. *Bottom:* Trace width Vs. printhead speed. **(G)** *Top:* Trace height Vs. needle gauge. *Bottom:* Trace width Vs. needle gauge. Notes: In (**E-G**) (1) the color of each box and dot markers corresponds to the mean trace resistance in the colorbar; (2) ink concentration: 42 mg mL^−1^; (3) n = 10 samples for each condition. **(H)** Contact angles between 20 mg mL^−1^ Ti_3_C_2_T*_x_* and PET, glass, polyimide, and PDMS substrates.

We next quantified the effect of ink concentration on the resistance and electrical conductivity of the printed traces. Increasing ink concentration directly resulted in higher bulk conductivity and decreased trace resistance across several measured trace lengths (**Table S1**). Specifically, traces printed from the highest Ti_3_C_2_T*_x_* concentration (42 mg mL^−1^) yielded 1.6x and 1.2x higher conductivity (3,900 S ± 460 S cm^−1^) than 35 mg mL^−1^ and 40 mg mL^−1^, respectively **(Figure 2C)**. Further, as trace length increased from 1 cm to 3 cm for the 42 mg mL^−1^ Ti_3_C_2_T*_x_* concentration, the trace resistance increased linearly from 20.8 ± 8.6 Ω to 94.8 ± 16.7 Ω, with the 3 cm trace resistance being 2.0x and 1.3x lower than for the 35 mg mL^−1^ and 40 mg mL^−1^ concentrations, respectively (**Figure 2D)**. Based on the combined rheological and conductivity results, the 42 mg mL^−1^ Ti_3_C_2_T*_x_* inks were used for all subsequent device fabrication.

We then evaluated how key process parameters, such as layer count, print speed, and needle gauge, influenced the geometry and resistance of printed traces (**Table S2)**. Unless otherwise specified, traces were printed with a 32-gauge needle at 600 mm s^−1^. Increasing the number of printed layers from one to four produced a linear increase in trace height with a negligible effect on trace width (*height_1-4_*: 2.6 ± 0.4 µm to 6.9 ± 0.9 µm; *width_1-4_*: 228.3 ± 21.1 µm to 247.1 ± 33.8 µm) (**Figure 2E**). As the number of print passes increased, the trace resistance decreased consistently but became nearly constant by the fourth layer (layer 1: 181.4 ± 33.0 Ω; layer 2: 124.4 ± 35.9 Ω; layer 3: 79.6 ± 17.2 Ω; layer 4: 61.6 ± 13.6 Ω). Varying velocity of the printhead from 200 mm s^−1^ up to 800 mm s^−1^ affected both trace height and width (**Figure 2F**), with slower speeds producing greater material deposition per unit length, resulting in taller, wider traces with lower resistance (*height_200-800_:* 7.3 ± 1.2 µm to 3.6 ± 0.5 µm; *width_200-800_*: 342.2 ± 30.2 µm to 190.1 ± 21.1 µm; *resistance_200-800_:* 68.2 ± 37.3 Ω to 160.3 ± 57.6 Ω). The needle gauge also influenced trace dimensions (**Figure 2G**), where finer needles (34 gauge; inner diameter 0.051 mm) produced narrower traces than wider needles (27-gauge, inner diameter 0.21 mm), while trace height remained relatively unchanged across gauges. (*height_27-32_*: 2.8 ± 0.5 µm to 3.3 ± 0.6 µm; *width_27-32_*: 356.5 ± 31.0 µm to 172.9 ± 30.3 µm).

Substrate hydrophilicity further affects the print morphology. We measured the results for a low-concentration Ti_3_C_2_T*_x_* ink (20 mg mL^−1^) and different substrates at increasing levels of hydrophobicity: PET (55.3°), glass (62.9°), PI (80.5°), and PDMS (111.4°, **Figure 2H**). As expected, the substrate wettability affects the final dimensions of the dried Ti_3_C_2_T*_x_* traces, with wider traces resulting from ink spread on more hydrophilic substrates (glass: 266.3 ± 15.2 µm, PI: 219.1 ± 17.4 µm, *n = 45 for each substrate; 42 mg mL^−1^ Ti_3_C_2_T_x_ concentration)*.

### Electrochemical characterization of DIW-printed MXene electrodes

To characterize the electrochemical charge transfer properties of the DIW-printed MXene electrodes across relevant length scales, we fabricated a printed array with circular electrode contacts ranging from 2 mm down to 350 µm (2 mm, 1.5 mm, 1 mm, 750 µm, 500 µm, 350 µm; **Figure 3A**). For each size, we acquired electrochemical impedance spectroscopy (EIS), cyclic voltammetry (CV), and voltage transient (VT, a.k.a. multi-step chronopotentiometry) measurements to quantify the broadband impedance magnitude and phase, charge storage capacity (CSC), and charge injection capacity (CIC, all in 1x phosphate-buffered saline PBS). Taken together, these measurements allow an establishment of the size scaling of the interfacial electrochemical behavior of the DIW-printed MXene electrodes across different spatial scales.

**Figure 3.**
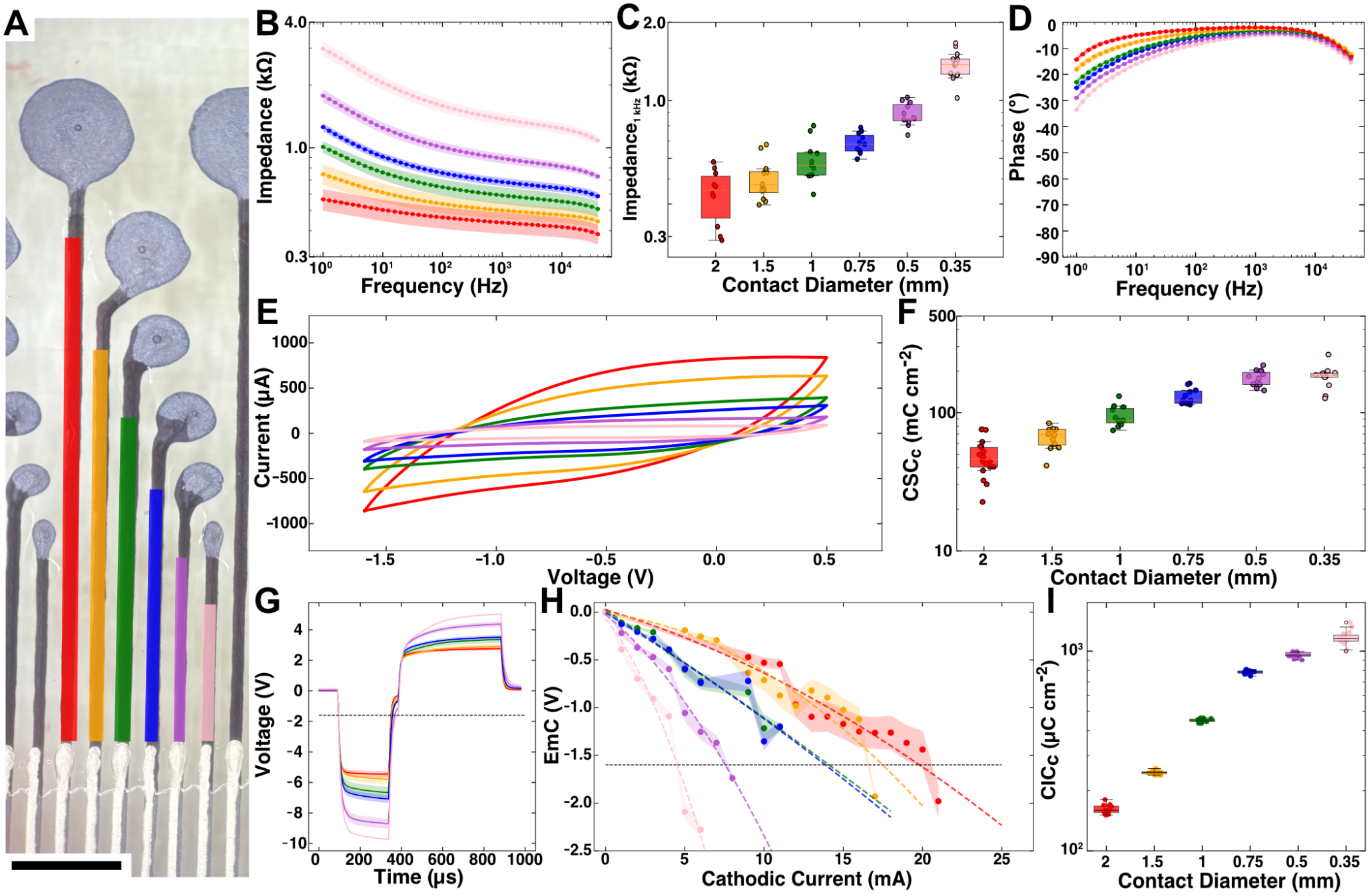
Electrochemical characterization of DIW-printed Ti_3_C_2_T*_x_* across different sizes. **(A)** Photograph of a representative Ti_3_C_2_T*_x_* array used for the size-dependent electrochemical characterization. Colors indicate contact sizes tested and reported in panels **B-I**. Scale bar: 2 mm. **(B)** Bode plot of impedance magnitude (1 Hz - 100 kHz). Lines represent the mean ± deviation. **(C)** 1 kHz impedance Vs. contact diameter. **(D)** Broadband phase magnitude (1 Hz - 100 kHz). **(E)** CV for different contact sizes, scanned from −1.6 V to 0.5 V at 500 mV s^−1^. Lines represent CVs taken from the 10^th^ scan of each contact size, averaged across all electrodes of the same size. **(F)** CSC_c_ Vs. contact diameter. **(G)** Average voltage transient during 250 µs biphasic, 10 mA charge-balanced current pulses. **(H)** Maximum negative polarization voltage (E_mc_) versus cathodic current for each contact size. Dashed lines: linear fit. Shaded region: standard deviation. **(I)** CICc Vs. contact diameter, calculated from the E_mc_-defined current limit. For all measurements, *n = 15 electrodes/size*.

EIS revealed interfacial impedance consistently below 2 kΩ for all sizes over the full frequency range (1 Hz – 100 kHz; **Figure 3B**, **Table 1**). As expected, the impedance magnitude scales inversely with contact size^70–73^: at the reference frequency of 1 kHz, the mean impedance magnitude increased from 438 Ω ± 98 Ω for the 2 mm contacts to 1.37 kΩ ± 165 Ω for the 350 µm contacts (**Figure 3C**, *n = 15 for each size*). Notably, the relatively modest increase in impedance across nearly an order-of-magnitude reduction in diameter indicates that highly efficient interfacial charge transfer is preserved in the DIW-printed MXene microelectrodes even at submillimeter dimensions. In the phase response, across all sizes, the DIW-printed electrodes exhibited a predominantly resistive behavior, with phase angles > −10° at 100 Hz and > −35° across the entire frequency range (**Figure 3D)**. As the electrode diameter decreased, a gradual shift toward more capacitive behavior was observed, particularly at lower frequencies, consistent with the increasing relative contribution of capacitive double-layer charge transfer as geometric area decreases.^74^

**Table 1.** Summary of electrochemical properties of DIW-printed MXene Microelectrodes as a function of the contact diameter (n = 15 contacts/size measured across 15 different arrays).

| **Diameter (mm)** | **\|Z\|<sub>1 kHz</sub> (Ω)** | **\|Z\|<sub>10 Hz</sub> (Ω)** | **Charge (µC)** | **CSCc (µC cm<sup>-2</sup>)** | **Current (mA)** | **CICc (µC cm<sup>-2</sup>)** |
|---|---|---|---|---|---|---|
| **2.0** | 438.1 ± 97.9 | 503.8 ± 115.3 | 1472.3 ± 539.1 | 46.9 ± 17.2 | 19.8 ± 0.8 | 157.6 ± 5.3 |
| **1.5** | 501.0 ± 87.3 | 610.6 ± 122.7 | 1180.7 ± 203.5 | 66.8 ± 11.5 | 17.5 ± 0.1 | 247.4 ± 3.3 |
| **1.0** | 591.5 ± 104.7 | 761.6 ± 118.2 | 748.3 ± 128.6 | 95.3 ± 16.4 | 14.1 ± 0.2 | 448.8 ± 8.4 |
| **0.75** | 685.8 ± 59.2 | 905.8 ± 73.9 | 583.4 ± 75.6 | 132.1 ± 17.1 | 13.8 ± 0.2 | 784.6 ± 12.8 |
| **0.5** | 889.2 ± 86.9 | 1247.5 ± 142.3 | 349.5 ± 45.1 | 177.9 ± 22.9 | 7.6 ± 0.2 | 962.3 ± 30.0 |
| **0.35** | 1372.6 ± 165.1 | 2050.3 ± 290.9 | 176.1 ± 30.9 | 183.0 ± 32.2 | 4.5 ± 0.3 | 1177.8 ± 128.3 |

To establish the electrochemical water window (i.e., range of voltages at the electrode interface that minimize the risk of harmful water hydrolysis during stimulation), we acquired wide-scan CV measurements in the −1.9 V to +0.9 V range (**Figure S2**). We observed onset of water reduction near - 1.8 V and a sharp anodic onset from water oxidation beginning ∼+0.7 V, which is consistent with prior water window limits for Ti_3_C_2_T*_x_* MXene micro- and mesoscale electrodes.^74,75^ Therefore, we selected - 1.6 V and +0.5 as conservative cathodic and anodic limits, respectively, and acquired all of the subsequent CV measurements within these limits.^38^ CVs at 500 mV s^−1^ (*n = 15 for each size*) are shown in **Figure 3E**. Across all electrode diameters, the voltammograms exhibited the predominantly capacitive behavior previously reported for Ti_3_C_2_T*_x_* MXene neural interfaces.^76–78^ As expected, the total enclosed charge (Q) decreased with electrode diameter, reflecting the effect of the reduction in surface area available for charge transfer. The cathodic charge storage capacity (CSCc) was calculated by integrating the cathodic current over time and normalizing the resulting charge by the geometric electrode surface area. Despite the reduction in total stored charge for the smaller contacts, the area-normalized CSCc increased with decreasing electrode diameter (**Figure 3F**). Specifically, CSCc increased from 47 mC cm^−2^ ± 17 mC cm^−2^ for the 2 mm electrodes to 183 mC cm^−2^ ± 32 mC cm^−2^ for the 350 µm contacts. This nonlinear scaling behavior is consistent with prior reports of MXene and other roughened electrode systems,^73,79^ where the smaller electrodes exhibit higher apparent charge storage density due to increased edge-to-area ratios.

To evaluate charge injection properties of the DIW-printed electrodes, voltage transient measurements were acquired using charge-balanced, cathodic-first 10 mA, 250 µs biphasic current pulses (**Figure 3G)**. For all electrode sizes, the voltage transient response showed a rapid access voltage drop followed by a polarization phase during the cathodic pulse, and recovery before and after the anodic phase. The relationship between injected current and resulting E_mc_ was approximately linearly correlated with the contact diameter (**Figure 3H**). Consistent with the CSCc trends, the CICc showed an inverse dependence on contact diameter (**Figure 3I**), ranging from 157.6 ± 5.3 µC cm^−2^ for the 2 mm to 1,177.8 ± 128.3 µC cm^−2^ for the 350 µm contacts. Despite the reduction in geometric surface area, the submillimeter electrodes maintained a remarkably high charge injection capacity across all sizes.

### *In vivo* cortical recording and stimulation in the rat brain

To demonstrate high-density cortical recording and stimulation in the rat brain, we designed a 10-channel array with 350 µm diameter contacts and 500 µm pitch, (**Figure 4A**). The entire workflow, from DIW printing, electrochemical testing, and PCB connectorization was completed within the 24 hours ahead of the *in vivo* experiments, with a yield of 10 ready-to-use and fully functional arrays produced in a single printing session.

**Figure 4.**
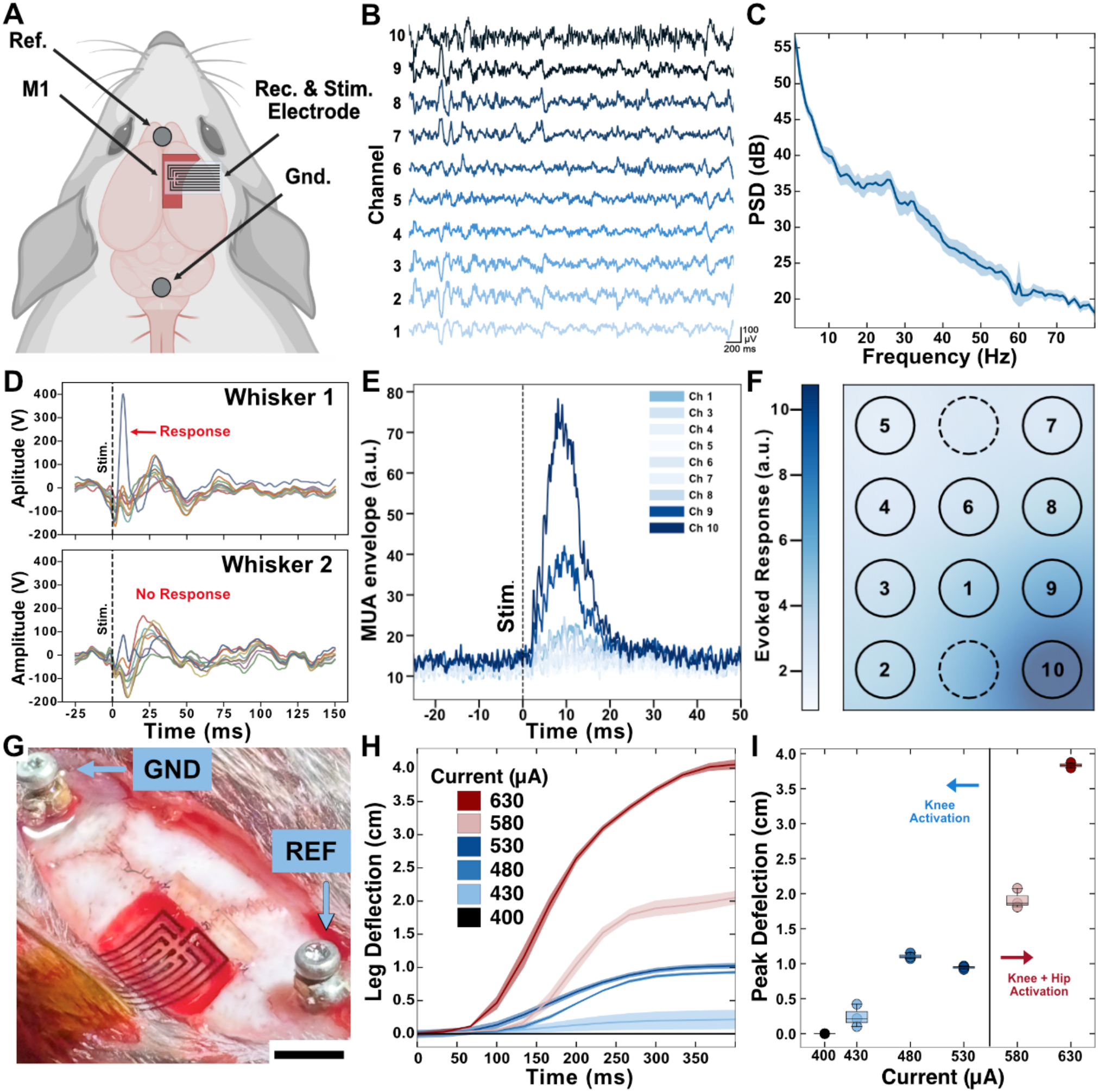
*In vivo* cortical recording and stimulation with 10-channel DIW-printed Ti_3_C_2_T*_x_* arrays. (A) Schematic of a 10-channel array placed on the motor cortex (M1) of the rat brain. Reference (Ref.) and ground (Gnd.) skull-screw locations are also shown. **(B)** Raw microECoG traces from all 10 electrode channels over a 5-second window. **(C)** PSD plot showing characteristic 1/f response across frequencies (1 - 80 Hz). Solid line: mean across channels. Shaded area: standard deviation. **(D)** Trial-averaged evoked cortical responses for each of the 10 electrode channels placed over sensory cortex, aligned to mechanical whisker stimulation onset. Whisker 1 produced a clear time-locked cortical response across a subset of channels, whereas Whisker 2 showed no dominant evoked response across the recording channels. Dashed line indicates stimulus onset (*n = 42 trials*). Traces are colored to distinguish individual electrode channels. **(E)** Multiunit activity (MUA, 300 - 3000 Hz) envelope across the 10 recording channels for Whisker 1, aligned to the whisker stimulation (t = 0). Channel-wise traces are color-coded by whisker-evoked response magnitude, with darker shades indicating stronger evoked responses. (**F)** Spatial map of channel-wise whisker-evoked response magnitude (A.U.), computed as the trial-averaged increase in MUA envelope over 0 −30 ms post-stimulus relative to the pre-stimulus baseline. Values are interpolated across the array to visualize the spatial distribution of evoked activity. Dashed circles indicate unoccupied electrode positions in the array layout. **(G)** Photograph of the MXene electrode array placed on an exposed cortical surface during a stimulation experiment. Scale bar: 2 mm. **(H)** Average leg deflection in response to increasing electrical stimulation (400 - 630 µA). Solid line: mean deflection. Shaded regions: standard deviation. **(I)** Peak hindlimb deflection as a function of stimulation amplitude, revealing discrete recruitment of knee-only versus concurrent knee and hip activation.

In all the *in vivo* experiments (*n = 3*), the dura was left intact and the 10-channel arrays were placed epidurally over the sensorimotor cortex of the anesthetized rats. Micro-ECoG recordings showed spontaneous activity across all ten channels (**Figure 4B**), with stable baseline amplitudes (RMS : 10.4 ± 2.9 µV) and consistent signal quality (SNR: 17.9 ± 2.3 dB) across the entire 1-hour recording period. Power spectral density analysis revealed the expected 1/f spectral profile characteristic of cortical field potentials, extending through the gamma band (**Figure 4C**). Importantly, we did not observe any discernible contamination of the signal from 60 Hz line noise or its harmonics in all the 3 *in vivo* recording experiments (**Figure 4C; Figure S3 A-C**), likely due to the low impedance of the electrodes and stable contact with the cortex. To assess whether the arrays could resolve global and physiologically relevant brain state changes, we monitored cortical activity during controlled modulation of the isoflurane anesthesia depth. As the isoflurane concentration was gradually reduced, spontaneous neural activity increased while burst suppression (i.e., quiescent periods) decreased (**Figure S3D**). Quantification of the ratio of spontaneous and burst suppression periods, referred to as the burst-suppression ratio (BSR), revealed a clear decline with decreasing anesthesia depth (43.6% to 2.9 %), accompanied by a corresponding increase in heart rate (372 bpm to 408 bpm, **Figure S3E**),^80^ demonstrating that the DIW-printed arrays are sensitive to global cortical state transitions and capable of tracking slow neurophysiological dynamics.

We next evaluated the spatial selectivity of the arrays with a device placed epidurally over the primary somatosensory cortex (S1) during controlled contralateral whisker stimulation. Mechanical deflection (0.4 mm peak displacement, 4-ms ramp/plateau waveform, 0.5 Hz repetition) of the first whisker, Whisker 1, produced a clear, time-locked cortical response across five electrode contacts in the 10-channel DIW array (**Figure 4D**). Notably, the evoked response was maximally localized to a single electrode (channel 10), with immediately adjacent channels (e.g., Ch. 9 and Ch. 1) exhibiting progressively attenuated responses. Time-frequency analysis revealed a stimulus-locked increase in high-frequency activity, with the most prominent modulation observed in the multi-unit activity frequency band (MUA; 300–3000 Hz), with peak power centered near ∼ 650 Hz (**Figure 4E, S4**). Concurrent but smaller increases were also observed in the high-gamma range (70-150 Hz) in select electrodes, while lower-frequency bands exhibited comparatively modest changes, consistent with localized sensory cortical activation. Importantly, the maximal evoked response was spatially confined to a single 350 µm electrode in the lower-right quadrant of the array, with adjacent channels showing markedly reduced modulation, and the most spatially distal channels (e.g., Ch. 4 – Ch. 7) showing almost no cortical activation at all **(Figure 4F**). Finally, under identical conditions, deflection of a second whisker, Whisker 2, did not produce a detectable cortical response, confirming stimulus specificity and highlighting the array’s ability to resolve spatially distinct sensory inputs at submillimeter resolution.

We next evaluated the feasibility of using the same DIW-printed Ti_3_C_2_T*_x_* arrays for spatially and muscle-selective cortical microstimulation *in vivo* (n = 2). The array was positioned epidurally over the motor cortex (M1), and charge-balanced monopolar biphasic pulse trains (0.2 ms/phase, 100 pulses/train) of increasing intensity (400-630 µA) were delivered through selected electrodes with the skull screw serving as the return channel. Cortical microstimulation reliably evoked contralateral hindlimb movements when stimulating through channels 5 and 6 of the array, while stimulation through other channels (Ch. 1, Ch. 9, Ch. 10) did not elicit any detectable responses, demonstrating spatially selective activation of motor activity. For channels that elicited a response, evoked motor output scaled with stimulation amplitude: lower currents preferentially recruited distal musculature of the hindlimb, whereas higher amplitudes produced more extensive limb activation, including hip movement (**Figure 4G-I**). Peak limb deflection increased monotonically with injected current, exhibiting a brief plateau during isolated distal recruitment before increasing again upon proximal muscle engagement. Together, these results demonstrate reliable and graded stimulation-evoked motor recruitment using the DIW-printed MXene arrays.

In addition to the manufacturing scalability and throughput, the DIW-printed Ti_3_C_2_T*_x_* neural arrays offer the advantage of being reusable. As a demonstration, a 10-channel array previously used for *in vivo* recording and stimulation was re-tested after approximately 8 months of ambient storage in acute epidural recordings. Broadband recordings remained stable, preserving the characteristic 1/f spectral profile and absence of line noise (**Figure S5A,B**) across all 10 electrode channels. Impedance spectroscopy performed before and after *in vivo* use – and following long-term storage – showed modest increases in magnitude at 1 kHz (Jan. |Z_1 kHz_, _pre_| = 1.31 ± 0.27 kΩ; Jan. |Z_1 kHz_, _post_| = 2.02 ± 0.58 kΩ; Sep. |Z_1 kHz_, _pre_| = 4.18 ± 3.26 kΩ; Sep. |Z_1 kHz_, _post_| = 14.53 ± 13.77 kΩ) but ultimately remained within ranges suitable for neural recording (**Figure S5C-E**), indicating maintained electrochemical functionality after extended shelf storage.

### Intraoperative human recordings with a high-density DIW-printed MXene ECoG array

To evaluate clinical compatibility of the DIW-printed Ti_3_C_2_T*_x_* neuroelectronics, we first assessed device compatibility with hospital-grade steam autoclave sterilization (134 °C). The arrays were pre-connectorized to a custom PCB adapter and packaged in a high-temperature resin enclosure prior to sterilization (**Figure S6A**). Broadband impedance spectra remained stable after autoclave sterilization (**Figure S6B**), with the distribution of 1 kHz impedance values across the array (*n = 64* contacts) showing minimal shift (**Figure S6C**). Likewise, cyclic voltammetry profiles, cathodic charge storage capacity, voltage transient responses, and charge injection capacity exhibited negligible change following sterilization (**Figure S6D-G**). These results indicate that the DIW-printed Ti_3_C_2_T*_x_* arrays maintain electrochemical integrity under standard clinical sterilization workflows – in agreement with prior reports for both microfabricated and laser-machined Ti_3_C_2_T*_x_* devices.^81^

To demonstrate the suitability of large-scale, high-density intraoperative human brain monitoring with custom-prototyped Ti_3_C_2_T*_x_*, we acquired subdural microECoG recordings in a patient undergoing resective surgery for drug-resistant epilepsy. The printed array consisted of 126 channels arranged in a rectangular 7×18 grid with 500 µm contacts and 3 mm pitch (**Figure 5A**). Reference and ground electrodes were integrated on the array, with each consisting of six 1.5 mm contacts printed along the distal end. Following the preparation of the resection zone over the temporal lobe, the sterile array was placed directly onto the exposed cortical surface. The device conformed closely to the cortical curvature and was secured using standard surgical practice, while backend ribbon cables were routed to the acquisition processor (Ripple Grapevine; **Figure 5B, S7A**). With the device securely in place on the cortex, the backend connectors were plugged into the signal acquisition processor (Ripple Grapevine). Neural signals from all 126 channels were recorded at 30 kHz over a continuous 15-minute resting-state recording acquired under general anesthesia.

**Figure 5.**
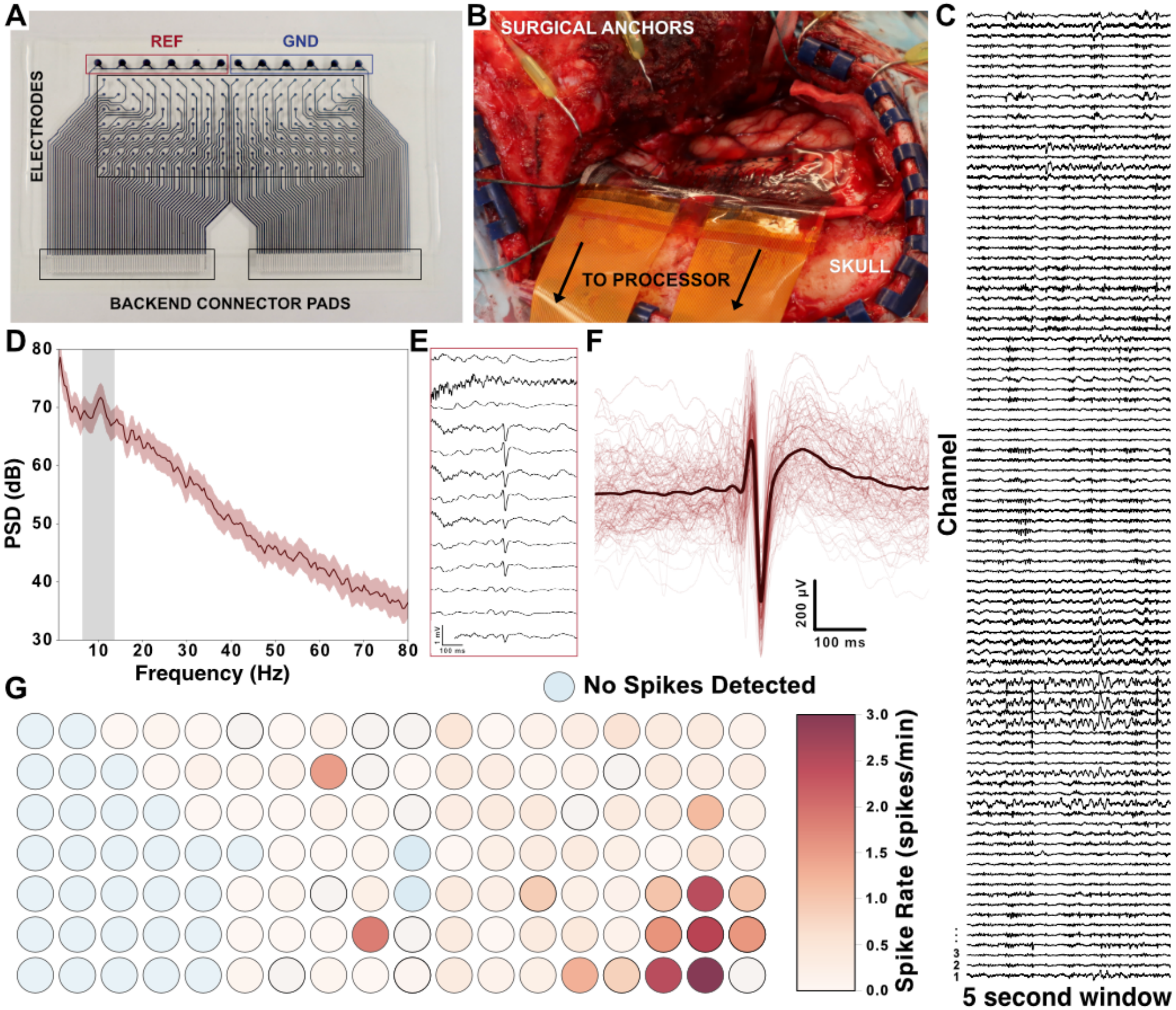
Human intraoperative cortical recording of normal and pathological activity using a high-density 126-channel DIW-printed, high-density Ti_3_C_2_T*_x_* microECoG array. (A) 126-channel 7 x 18 micro-ECoG array with a row of larger contacts on top for internal reference (REF) and ground (GND). *Note: Reference and ground are not connected to one another on the device.* (B) Surgical implantation and cortical coverage with a flexible Ti_3_C_2_T*_x_* microECoG array during an intraoperative brain mapping and resection procedure. **(C)** Full-bandwidth neural recordings during resting state show low-noise, high-quality microECoG signals across the array. Per-channel amplitude scale of 200 µV. **(D)** Power spectral density averaged across all channels, showing clear alpha power and an absence of 60 Hz electromagnetic interference artifact. **(E)** Zoom-in view of a multichannel epileptic spike event across a subset of adjacent electrode channels. **(F)** Overlay of all detected epileptic spike waveforms (red, n = 175 spikes) with the mean waveform in black. **(G)** Spatial map of epileptic spike rates (spikes/minute) across the 126-channel micro-ECoG array, highlighting a focal region of epileptiform activity. Circle colors correspond to spike rate values in the colorbar.

Full-bandwidth recordings captured stable, low-noise spontaneous cortical activity across the array (**Figure 5C**). The power spectral density averaged across channels during the first five minutes of the recording showed the expected 1/f spectral profile with a prominent alpha-band peak characteristic of anesthetized cortex (**Figure 5D**). Notably, there was no presence of 60 Hz line noise or harmonic contamination observed across the array. During the intraoperative recording session, spatially localized interictal epileptiform discharges (i.e., interictal spikes) were detected on a subset of adjacent electrodes (**Figure 5E**). A total of 175 spike events were extracted and averaged from across all channels to generate a representative waveform morphology (**Figure 5F**). Mapping the spatial distribution of spike occurrence rates (spikes/min) across the array revealed a focal region of elevated epileptiform activity (**Figure 5G**), demonstrating the ability of the high-density arrays to resolve fine-scale pathological dynamics in the human brain. Post-operative impedance mapping performed seven months after the intraoperative deployment of the array showed that the majority of channels remained within functional impedance ranges (|Z| < 500 kΩ), with only a small subset (12/128 electrodes) exceeding 500 kΩ, which was likely caused by device handling after the recording session (**Figure S7B,C**). This further supports the structural and electrochemical stability of the printed devices following intraoperative deployment. Collectively, these results demonstrate that the fully printed DIW MXene micro-ECoG arrays are compatible with standard sterilization workflows and are capable of acquiring high-fidelity, spatially resolved human cortical recordings in an intraoperative clinical environment.

### Intraoperative mapping of auditory-evoked and state-dependent cortical dynamics recorded from the human superior temporal gyrus

To evaluate whether the DIW-printed MXene microECoG array could resolve region- and task-specific cortical activity in the human brain, in a second patient we intraoperatively mapped stimulus-locked human cortical responses in the superior temporal gyrus (STG). During the continuous 15-minute recording session under general anesthesia, the patient was presented with spoken audio delivered through an external speaker while broadband neural activity was acquired across the 126-channel array (**Figure 6A,B**).

**Figure 6.**
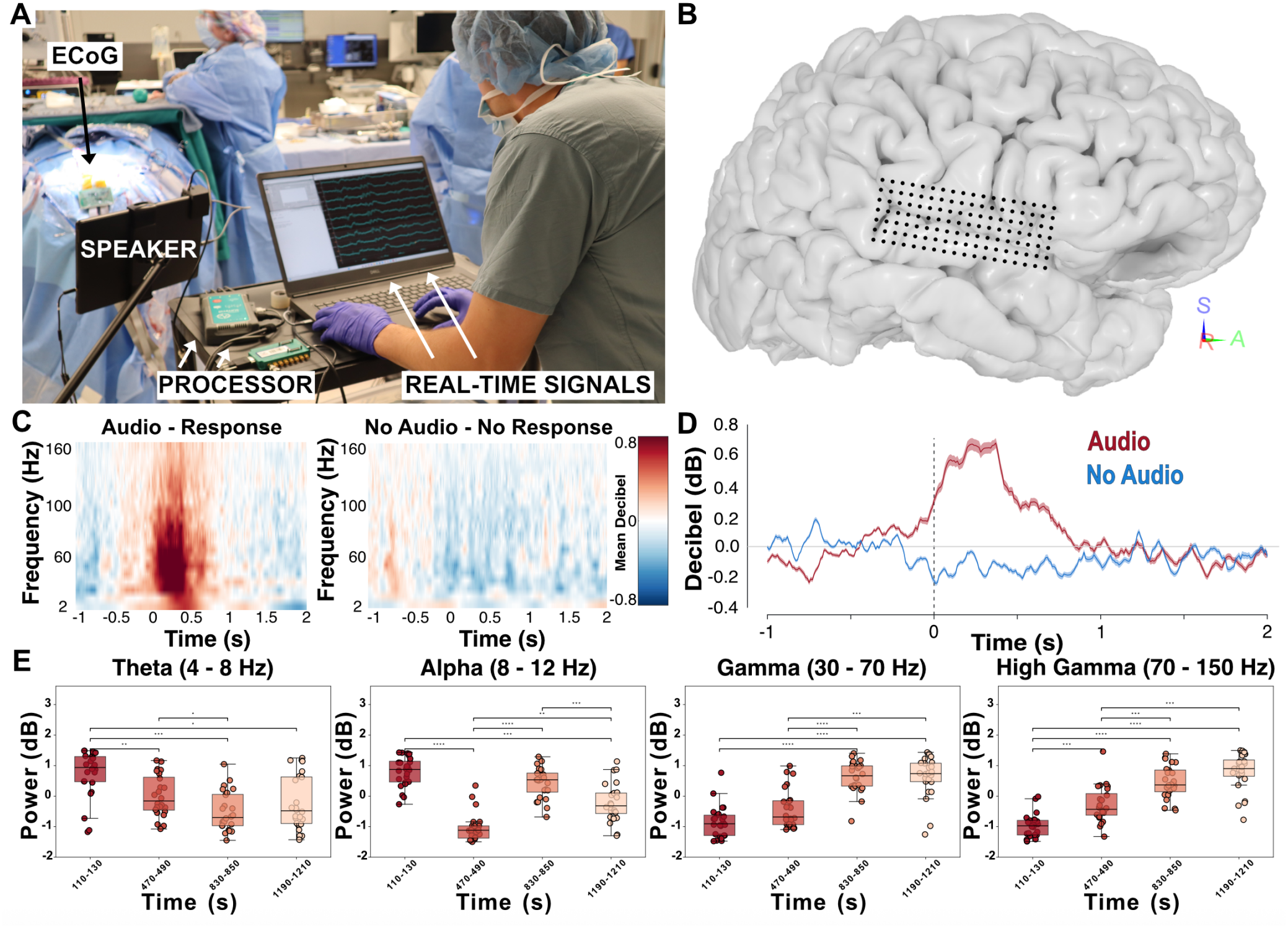
Intraoperative recordings of auditory-evoked and state-dependent cortical dynamics in the human brain. **(A)** Experimental setup in the operating room during auditory stimulation and cortical recording. **(B)** 3D reconstruction of the right hemisphere with the approximate placement of a 126-channel microECoG array over the superior temporal gyrus. **(C)** Average time-frequency response across electrodes for Audio (*left*) and No Audio (*right*) trials. *n = 400 trials per condition*. **(D)** Mean broadband gamma power (70 - 150 Hz) across 400 random trials of audio and 400 trials of non-audio. Power increases significantly following audio onset (t = 0) only in the *Audio* condition (red). **(E)** Band power during emergence from anesthesia over a ∼20-minute recording window, shown for four frequency bands. Box plots represent time-binned power across electrodes. As the patient transitions toward wakefulness, low-frequency activity (theta and alpha) decreases while higher-frequency activity (gamma and high gamma) increases.

Time-frequency analysis, aligned to the onset of individual spoken words, revealed a clear, stimulus-locked increase in high-frequency gamma activity. Averaged across all responsive electrodes, ‘Audio’ trials exhibited a pronounced broadband power increase following stimulus onset that was absent in matched ‘No-Audio’ control periods, with a peak activation occurring around 250 ms after stimulus onset (**Figure 6C**). Quantification of the high-gamma band (70-150 Hz) confirmed a significant post-stimulus power increase in the ‘Audio’ condition relative to ‘No-Audio’ trials (n = 400 trials per condition), consistent with well-established auditory cortical activation in human STG (**Figure 6D**).

In addition to fast sensory responses, we assessed whether the array could resolve slower cortical state transitions during emergence from anesthesia. In a separate patient, band power was computed across the key frequency bands (theta, alpha, gamma, high gamma) over a ∼20-minute window as anesthetic depth decreased. As the patient progressed toward a lighter anesthetic state, low-frequency activity (theta and alpha) decreased while higher-frequency activity (gamma and high gamma) increased across the array (**Figure 6E**). These frequency-dependent shifts are consistent with well-established signatures of cortical arousal.

Collectively, these results demonstrate that DIW-printed, high-density Ti_3_C_2_T*_x_* microECoG arrays can track both rapid sensory-evoked dynamics and slower state-dependent neural changes in the human cortex.^82–84^

## DISCUSSION

In this work, we established a fully printed DIW fabrication process for rapidly producing high-resolution, flexible Ti_3_C_2_T*_x_* MXene-based neural arrays and demonstrated their functionality across benchtop, rodent, and human intraoperative settings. By integrating printable, transparent, low-temperature polyimide, additive-free Ti_3_C_2_T*_x_* MXene conductive ink, and PDMS support layers within a single multi-material pipeline, the platform enables layer-by-layer device fabrication without reliance on photolithography or cleanroom infrastructure. Notably, with this high-throughput process, full device fabrication from design, printing, and backend integration can be completed in less than 24 hours. Electrochemical characterization revealed that DIW-printed Ti_3_C_2_T*_x_* electrodes maintain remarkably low broadband impedance, as well as high charge storage and charge injection capacity across contact diameters from 2 mm to 350 µm. Importantly, submillimeter contacts preserved strong electrochemical performance, supporting the feasibility of high-density microscale cortical interfaces fabricated via additive methods. *In vivo* studies further demonstrated high-fidelity cortical recordings, sensitivity to global brain state transitions, spatially localized sensory responses, and reliable stimulation-evoked motor activation in rodents. Finally, intraoperative human recordings demonstrated that this DIW process allows rapid prototyping and deployment in less than a week of custom high-density and high-channel-count microECoG arrays capable of capturing clinically relevant cortical dynamics across multiple timescales and at high spatiotemporal resolution, such as spatially focal epileptiform activity, rapid auditory-evoked high-gamma responses, and slower anesthesia-dependent state transitions. Collectively, these results establish DIW-printed MXene arrays as a viable and scalable approach for high-resolution neuroelectronic interfaces.

Beyond device-level performance, a core foundation of this work is the introduction of a fabrication paradigm that fundamentally improves the speed, accessibility, and scalability of bioelectronic device development. Where conventional microfabrication workflows require specialized infrastructure, multi-week processing timelines, and significant material and energy inputs, the DIW platform enables a streamlined design-fabrication-deployment cycle where devices can be designed, printed, characterized, sterilized, and deployed for *in vivo* use within a single week. This rapid turnaround substantially lowers the barrier to exploring new device architectures, enabling iterative optimization across diverse scales, spatiotemporal resolutions, and applications (from small-animal neuroscience studies to large-animal models, and human translation). Moreover, the additive, material-efficient nature of DIW printing reduces fabrication waste and energy consumption,^25^ supporting a more sustainable approach to bioelectronic manufacturing. Together, these attributes position DIW not only as an alternative fabrication method, but as an enabling technology for accelerating discovery, improving accessibility, and expanding the practical deployment of high-performance bioelectronic interfaces.

Further, from a materials and performance perspective, the consistently low impedance and high charge injection capacity measured across submillimeter contacts highlight the suitability of Ti_3_C_2_T*_x_* MXene for high-resolution recording and stimulation. The favorable scaling of CSCc with decreasing diameter suggests efficient interfacial and bulk utilization, likely supported by the rough, high-surface-area electrode morphology. Importantly, these electrochemical properties were preserved following hospital autoclave sterilization and after ambient storage, supporting the practical robustness of the platform. Cost and manufacturability further highlight the versatility of this fully-DIW-printed platform. Where conventional clinical or research ECoG arrays often cost on the order of thousands of dollars per device, the material cost per DIW-printed array in this study is ∼$10, representing nearly a two-order-of-magnitude reduction in material cost. While full economic analyses are beyond the scope of this work, the additive process is inherently material-efficient and compatible with distributed fabrication, which may broaden accessibility to high-density neural interfaces. Finally, the modular nature of DIW printing provides substantial tunability. Device geometry can be adjusted through print parameters such as nozzle diameter, print speed, and layer count, enabling application-specific optimization of trace resistance and feature size. The conductive ink itself is also interchangeable, suggesting that future implementations could incorporate alternative conductors (for example, Au, Ag, or stretchable polymer composites) to tailor mechanical or electrochemical properties for specific use cases.

Within the neural interface space, this fabrication paradigm provides a practical route to address a long-standing tradeoff between spatial coverage and electrode density. Traditional microfabricated arrays can achieve high resolution but often over limited areas, whereas clinical hand-assembled grids typically provide broad coverage with relatively sparse contacts. The DIW approach demonstrated here enables simultaneously large-area and high-density cortical interfaces, which may be particularly valuable clinically for functional brain mapping and experimentally for motor, sensory, speech, and visual BCIs.^85–88^ In clinical contexts, such arrays could support high-density cortical mapping combined with focal microstimulation to help delineate functional from pathological tissue during tumor or epilepsy resections. Further, because device layouts can be completely customized by the user, the platform also opens the possibility of patient-specific cortical arrays tailored to the size and geometry of an individual craniotomy. Similarly, application-specific designs could prioritize coverage of targeted regions (for example, motor cortex in BCI prosthetic applications) without allocating channels to unused or unnecessary cortical areas. Beyond the specific cortical recording and microstimulation applications demonstrated here, this DIW process flow is inherently generalizable across bioelectronic systems. Because device architectures are digitally defined and the printing process is compatible with a range of conductive inks and substrates, the same workflow can be extended to both implantable and wearable interfaces across a wide range of sensing modalities. This flexibility enables application-specific designs that are difficult to achieve with conventional manufacturing approaches.

The limitations of the present study should be noted. First, the devices were evaluated primarily in acute and sub-chronic settings, and chronic implantation was not assessed. Although the materials and encapsulation strategies are compatible with longer-term use, dedicated chronic studies will be required to evaluate long-term stability, tissue response, and encapsulation integrity. Short-term monitoring applications such as 7-10 day recordings in patients staying in the epilepsy monitoring unit (EMU) may represent an initial translational pathway. Second, while the DIW platform is compatible with multi-conductive-layer fabrication, the present work focused on single-conductive-layer routing. Multiple conductive layers within the DIW architectures could substantially increase channel density and routing complexity and represent an important direction for future investigation. Next, although we demonstrated robust cortical stimulation in rodents and intraoperative recording in humans, combined recording-and-stimulation studies in human subjects were not performed due to regulatory constraints. Further, the broader material versatility of the platform was not exhaustively explored. While Ti_3_C_2_T*_x_* MXene provided excellent performance in this study, future work should evaluate resolution and feature size limits as well as alternative conductive and stretchable inks to expand the mechanical and functional design space. Finally, it is important to acknowledge that one intraoperative dataset was affected by a transient acquisition hardware malfunction that prevented streaming from a subset of channels. Postoperative impedance mapping confirmed that the affected channels were functional at the device level, indicating a processor-side issue rather than electrode failure. Similarly, in one rodent experiment, a small number of channels were compromised due to connectorization issues. Although the majority of channels performed nominally, further engineering of backend integration will improve system robustness.

In summary, we present a fully additive, multi-material DIW platform for rapidly fabricating high-resolution MXene-based cortical interfaces and demonstrate its performance from benchtop electrochemistry through rodent neurophysiology to human intraoperative recording. Beyond enabling high-performance devices, this work establishes a scalable and accessible fabrication paradigm that supports rapid design–fabrication–deployment cycles on the timescale of days rather than weeks. By lowering the barriers to customization, iteration, and distributed manufacturing, this approach has the potential to fundamentally accelerate the development and translation of bioelectronic technologies across neuroscience research, clinical diagnostics, and therapeutic applications. Continued advances in multilayer integration, chronic validation, and clinical workflow integration may further position DIW-printed neural interfaces as a versatile and rapidly deployable alternative to conventional and microfabricated systems.

## MATERIALS AND METHODS

### Ti_3_C_2_T_x_ MXene Synthesis

Aqueous Ti_3_C_2_T*_x_* dispersions were synthesized and provided by MuRata Manufacturing Co., Ltd. The dispersions were synthesized using their minimally intensive layer delamination (MILD) protocol, where the aluminum is etched from the MAX phase (TI_3_AlC_2_ powder) with a combination of 12 M LiF and 9 M HCl. Synthesized Ti_3_C_2_T*_x_* was then provided in ∼100g tubs in ∼35 mg mL^−1^, ∼40 mg mL^−1^, and ∼42 mg mL^−1^ Ti_3_C_2_T*_x_* concentrations. All tubs were stored in the freezer prior to use (−20 ℃) and then stored in the fridge (−4 ℃) during use.

### DIW Printing Fabrication Protocol

#### Tool Parameters

DIW Printing was performed using the Voltera V One® PCB Printer. This tool was originally designed for rapidly prototyping custom printed circuit boards (PCBs), but was repurposed for this project to allow for the development of the DIW-printed microelectrodes. No physical modifications were made to the printer. All microelectrode devices were printed on 4×5 inch glass sheets that were 1/8 inch thick. All inks were printed from a 5cc syringe that directly loads into the V-One printer and can be dispensed with any ¼ inch, blunt-tip Luer-Lock syringe tip. For the purpose of printing the DIW MXene Microelectrodes, needle gauges never went wider than 25 gauge and never went thinner than 34 gauge. Printing parameters varied from ink to ink; however, standard parameters used unless otherwise specified are as follows. Dispense Height: 100 mm; Feed rate: 500 mm s^−1^; Trim length: 100 mm.

#### Polyimide Substrate Layer

NeXolve^TM^’s NovaClear® Polyimide was used to print a colorless, low-cure-temp, high-operating-temp polyimide. NovaClear polyimide was provided by NeXolve as a liquid resin with 300 grams of NovaClear resin in a Diglyme solution with a viscosity of approximately 10,000 cP, which was ideal for printing using the V-One printer. The transparent polyimide was loaded and refilled as needed from a 5cc syringe. Prints were conducted using a 25-gauge needle tip for this dispense. The base substrate was raster-printed on a clean glass carrier at a dispense speed of 900 mm s^−1^. Immediately after the first base layer was printed (usually between 3 and 20 minutes, depending on the device size), another layer was immediately printed prior to the first layer curing. This ensured a thick, mechanically robust substrate for every device. The total print time for the base PI substrate layers varied from 10 minutes to 1 hour, depending on the size of the device. Once both layers had been printed, the PI substrate was left to sit on the V-One print platform for 30 minutes to cure at room temperature. Immediately after, the device was cured at a ramping temperature up to 200 ℃ for 1 hour to ensure full curing of the PI. Finally, the cured PI base was rinsed thoroughly with water and wiped clean to remove any dust or residual particles.

#### MXene Layer

After optimizing the Ti_3_C_2_T*_x_* concentration, 42 mg mL^−1^ Ti_3_C_2_T*_x_* was used for all printed devices in this manuscript and was loaded into a 5cc printing syringe using a 32-gauge needle tip. All devices were printed with 2 to 3 layers of Ti_3_C_2_T*_x_* for each trace. Ti_3_C_2_T*_x_* traces were printed at a speed of 500 mm s^−1^ and allowed to cure at room temperature for 5 minutes between any sequential layers. Any defective traces that had gaps in the print were reprinted until the gap was filled. The MXene layer typically took between 3 and 40 minutes to print depending on the device form-factor. Once all devices had been printed, the device was left out at room temperature for 30 minutes to let any residual water evaporate from the traces.

#### Silver Paste Connecting Layer

Once the MXene layer finished curing, Voltera’s Conductor 3 silver ink passivated the bottom 1 cm of each MXene trace on the end where a backend connector would later be attached. Voltera’s Conductor 3 ink is a proprietary formulation; however, 70 – 90 % of the ink in the 5 cc syringe is silver nanoparticles. The Conductor 3 ink was printed as a single layer using a 30-gauge needle tip at a speed of 400 mm s^−1^. The conductive silver pads took less than 5 minutes to print for any device form factor printed. Once printed, the silver backend traces were cured first at a ramping temperature up to 60 ℃ for 30 minutes and then at 90 ℃ for an additional 15 minutes.

#### Polyimide Passivation Layer

Prior to printing the polyimide passivation layer, the entire system was allowed to cool back down to room temperature, and then an ice pack was placed on the tool surrounding the device to allow the print platform and device to cool to 20 ℃. This was done because, at elevated temperatures, the printed polyimide would cure too rapidly and would actually induce excessive and potentially damaging stresses on the Ti_3_C_2_T*_x_* traces due to the rapid PI shrinking. We found that a slow, gradual cure of the PI top layer had no adverse effects on the Ti_3_C_2_T*_x_* traces. Once the device and print platform were cooled to 20 ℃, the PI was printed using the same needle gauge and print speed as in the substrate layer as a single layer directly running over each and every Ti_3_C_2_T*_x_* trace from the top of the silver connector layer until just before the electrode contacts. This ensured that each trace was directly passivated with PI and yet kept the electrode contacts and the silver backend connector pads exposed. PI was printed in this manner as opposed to another raster print over the entire device again due to the PI being prone to shrinking in the direction of the printed lines during curing. Printing of the top PI layer took less than 5 minutes for any device geometry we tested. The PI layer was allowed to cure at room temperature for 1 hour, followed by a 200 ℃ heating step for 1 hour to ensure that the PI was fully cured.

#### PDMS Bulk Encapsulation Layer

Once the device had cooled back to room temperature, the final PDMS layer of the device was printed. Sylgard-184 PDMS was mixed in a 10:1 ratio of base to curing agent and degassed prior to being poured into the 5mm syringe. PDMS was raster-printed over the entire device with a 27 gauge needle at a speed of 900 mm s^−1^ in the same footprint as the initial PI base layer, with openings for the electrode contacts and backend silver pads. The PDMS layer provided a thick and robust layer that vastly improved the robustness of the device for handling once it had been removed from the glass carrier. The PDMS layer took less than 30 minutes to print for any device form factor used. Once printed, the device was cured for the last time for one hour at 80 ℃ to allow for the PDMS layer to finish curing.

#### ACF Backend Connector Bonding

Anisotropic conductive film (ACF) was used to connect the devices to custom flexible PCB boards using anisotropically conductive b-stageable epoxy adhesive (Creative Materials). The epoxy was spread on the gold connector pads of the custom flex PCB, and pre-cured for 2 minutes at 90 ℃. With the ACF epoxy now at a tacky consistency, it was aligned and manually pressed onto the silver connector pads of the device. Held in place by Kapton tape, the connector interface was then bonded using a soldering iron at 250 ℃ until a rigid connection was formed between the device and the flex PCB on each conductive channel. The bonded device was then cured in an oven at 80 ℃ for 1 hour.

#### Device Liftoff

Printed and connectorized devices were lifted off their glass carrier sheet using a few drops of DI water placed on the corner of a device. Capillary action pulled the water under the device and allowed it to float freely from the glass sheet with gently applied pressure from a pair of tweezers to the corner of the device with the water. Finished devices were then patted dry with particle-free KimTek wipes and stored in a low-humidity desiccator cabinet until use. All device designs shown in this work were designed, printed, connectorized, and lifted off within a single 8-hour period.

#### Optical Microscopy

Optical microscopy images of the DIW-printed Ti_3_C_2_T*_x_* microelectrodes were acquired using a Keyence VHX6000 digital microscope. Image magnification ranged from 50x up to 200x, with a vibration-reducing platform activated to prevent blur in higher magnification imaging. The Keyence microscope was used to analyze the trace width of the printed MXene traces when optimizing printing parameters. 3D depth composition was performed during acquisition of electrode contacts to resolve the image at multiple depths.

#### Scanning Electron Microscopy

SEM images of the DIW-printed Ti_3_C_2_T*_x_* microelectrodes were collected using a FEI Quanta 600 FE-SEM machine. All samples were grounded to the system using a combination of copper and carbon tape, which was adhered to the conductive traces via exposed openings strategically placed in the array design. Images of the Ti_3_C_2_T*_x_* contacts were collected under high vacuum at approximately 6×10^−4^ Pa. The spot size was held to 3 and the voltage was set to 10 keV. Image magnification ranged from 100x - 2000x.

#### EDX Spectroscopy

EDX spectra were collected on the same sample images as was acquired during SEM imaging, but the spot size was increased to 5 to increase the counts per second acquired by the sensor. Data collection was continued until an adequate signal-to-noise ratio was obtained, generally corresponding to at least ∼40,000 accumulated counts, which provides ∼±1% precision in elemental quantification. These standardized acquisition parameters yielded high-quality, reproducible EDX spectra across all microelectrode samples.

#### Atomic Force Microscopy

Atomic Force Microscopy surface mapping was collected using a Bruker Dimension Icon AFM machine in tapping mode in air. A Silicon tip cantilever (*f_o_* = 300 kHz) was used to characterize the sample. Samples measured were 500 µm diameter DIW-printed Ti_3_C_2_T*_x_* contacts from a subset of the device used in the intraoperative experiment. The scan size was 20 microns with an aspect ratio of 1 and was collected at a scan rate of 1 Hz. All data and mean surface roughness calculations were analyzed in NanoScope Analysis software (Bruker).

#### Raman Spectroscopy

Raman spectroscopy measurements were conducted directly on the surface of multiple DIW-printed Ti_3_C_2_T*_x_* contacts. All measurements were acquired using a Renishaw inVia Raman Spectrometer (Gloucestershire, UK). The acquisition time for all measurements was 10 seconds. The excitation intensity using a diode laser was 785 nm operated at 10% power (10.5 mW). All measurements were conducted by raster scanning from 100 – 1000 cm^−1^

#### Rheology

Rheological measurements were performed using a Discovery HR-3 Hybrid Rheometer (TA Instruments). 38, 40, and 42 mg mL^−1^ Ti_3_C_2_T*_x_* dispersions were prepared in small centrifuge vials before being loaded onto the instrument plate. Oscillatory shear tests were performed at 25 °C to determine the storage modulus (*G*’) and loss modulus (*G*’’) as a function of oscillation amplitude and frequency. For amplitude sweeps, the frequency was set to 10 rad s^−1^ and strain was varied from 0.01 to 10 %. For frequency sweeps, the amplitude was set to 1 %, and the frequency was varied from 0.1 to 100 rad s^−1^.

#### Conductivity Measurements

DC conductivity was measured with a Loresta-AX four-point probe. Samples were prepared by printing 4 large ∼2 cm x 2 cm squares directly onto a printed and cured polyimide substrate for each Ti_3_C_2_T*_x_* concentration. The samples were printed with a 32-gauge needle tip at 600 mm s^−1^. All squares were raster-printed with two layers. Conductivity was measured twice for each sample, resulting in n=8 measurements for each concentration. The film conductivity was then calculated from the measured sheet resistance (in Ω/sq) and the thickness measured with a 2D-profilometer.

#### Trace Geometry / Resistance Measurements

For the measurement of trace geometry and resistance profiles across printing parameters, samples were prepared by printing 20 mm long Ti_3_C_2_T*_x_* traces with larger contact pads at either end onto DIW-printed and cured polyimide substrates. A Ti_3_C_2_T*_x_* ink concentration of 42 mg mL^−1^ was used for all experiments. The number of printed layers, print speed, and dispense needle gauge were independently varied while maintaining all other printing parameters constant. Three independent samples, each consisting of four traces, were printed for each experimental condition (n = 12 traces per condition). All traces were air-dried at room temperature before geometry and resistance measurements.

#### Number of Layers

Traces consisting of one, two, three, and four printed layers were fabricated using a 32-gauge dispense needle at a print speed of 600 mm s^−1^. Successive layers were deposited directly over the preceding layer using an identical print path, with approximately 2 minutes of drying time between each print pass. Trace geometry and resistance were measured following deposition and drying of the final layer.

#### Print Speed

Traces were printed at four print speeds (200, 400, 600, and 800 mm s^−1^) using a 32-gauge dispense needle. All traces consisted of two printed layers, with ink dispensing settings held constant across all four print speeds.

#### Dispense Needle Gauge

Traces were printed using four different dispense needle gauges (27, 30, 32, and 34 gauge; Digi Key). All traces consisted of two printed layers and were fabricated at a print speed of 600 mm s^−1^.

#### 2D Profilometry

Trace height and width were characterized using a KLA Tencor P7 profilometer. Measurements were conducted with an applied stylus force of 1 mg, scan speed of 20 µm s^−1^, and sampling rate of 100 Hz. The instrument provided a vertical range of 327 µm with a vertical resolution of 0.1953 Å. Each scan was 2 mm in length. For analysis, scans were leveled relative to the underlying polyimide substrate using the profilometer’s leveling function, and trace height and width were manually extracted from the resulting profiles. Profilometry scans were acquired at multiple locations along the printed traces, with 10 height measurements and 10 width measurements analyzed per printing condition.

#### Resistance Measurements

Trace resistance was measured using a handheld digital multimeter in a two-point configuration. Measurement probes were manually placed on the contact pads at either end of each printed trace, with one resistance measurement collected per trace. Resistance measurements from 6 traces were analyzed per printing condition. The same measurement procedure was used to characterize length-dependent trace resistance across the three Ti_3_C_2_T*_x_* ink concentrations.

#### Three-Cell Electrochemical Characterization Setup

All electrochemical measurements were acquired with a Gamry Reference 600 potentiostat at room temperature in 0.01 M (1x) phosphate-buffered saline (PBS, pH 7.4). The experiments were conducted in a standard three-electrode electrochemical configuration, with the DIW-printed Ti_3_C_2_T*_x_* microelectrodes as working electrodes, a long graphite rod (Bio-Rad Laboratories, Inc.) as the counter electrode, and a single-frit Ag/AgCl electrode filled with saturated potassium chloride (KCl, 3 M) as the reference electrode. For all electrochemical experiments, voltage referencing was performed at 0 V Vs. the Ag/AgCl reference electrode.

#### Electrochemical Impedance Spectroscopy

Electrochemical Impedance Spectroscopy (EIS) curves were collected by applying a 10 mVrms sinusoidal AC voltage at decreasing frequencies from 100 kHz down to 1 Hz. For each electrode diameter, the Bode plots were obtained from the mean ± standard deviation (n=15 electrodes from 15 different arrays).

#### Cyclic Voltammetry

The anodic and cathodic voltage limits for the DIW-printed Ti_3_C_2_T_x_ electrodes were measured by sequentially increasing the cathodic and anodic potential limits until the voltammograms transitioned from a capacitive to predominantly resistive response (i.e., evidence of O_2_ or H_2_ formation). The voltage window limits for all the subsequent measurements were then held fixed at −1.6 V and 0.5 V, in agreement with prior reports.^75,89^ CVs were collected at 500 mV/s. Measurements started at 0 V and scanned in the positive direction first. Each microelectrode was subjected to 10 cycles of CV scans. Cathodic charge storage capacity (CSCc) for each contact diameter was calculated from the 10^th^ scan using **Equation 1**, where *I(t)* is the measured current as a function of time, *t* is time in seconds, and *A* is the geometric electrode surface area.

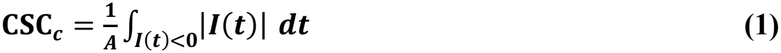

#### Voltage Transients

Voltage transient measurements were collected using stimulation pulses that were cathodic-leading, biphasic, and charge-balanced, where the anodic current was twice the duration and half the amplitude of the cathodic pulse to maintain charge neutrality and to remain below the more conservative anodic charge injection limit (+0.5 V). Each electrode was subjected to a series of 15-25 stimulation pulses at increasing cathodic current amplitudes (1-21 mA), with the range of applied currents adjusted according to electrode diameter (e.g., 1-6 mA for the 25 µm electrodes; 10-21 mA for the 500 µm electrodes). E_mc_ was calculated as the voltage 10 µs after the end of the cathodic current pulse. Maximum current amplitude and resulting charge injection capacity (CIC) were then calculated using the largest applied current amplitude where E_mc_ was below the cathodic limit (−1.6 V). For this study, none of the current pulses exceeded the anodic potential window limit and only exceeded the cathodic potential window limit due to the waveform asymmetry. The cathodic CIC was then calculated with **Equation 2**, where PW is the pulse width (500 µs), I_max_ is the maximum sub-potential window limit current amplitude, and A is the electrode surface area.

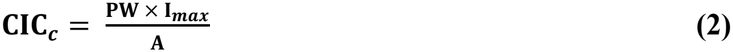

#### Autoclave Sterilization

DIW-printed Ti_3_C_2_T*_x_* microelectrode arrays were connectorized to a custom PCB adapter and housed in a custom high-temperature resin enclosure before sterilization. The enclosed devices were packaged in commercial steam sterilization wrapping with sterilization indicator tape. Steam sterilization was performed using a Primus PSS 500 autoclave with a vacuum cycle at 134 °C for 30 minutes, followed by a 20-minute drying period. To assess electrochemical stability following sterilization, EIS, CV, and voltage transient measurements were conducted before and after autoclave treatment using the protocols described above. Broadband impedance, cathodic charge storage capacity, and cathodic charge injection capacity were compared before and after sterilization.

#### Rodent Model Recording and Stimulation

Three adult female Long-Evans rats (Crl: LE, 280-315 g) were used for *in vivo* CNS neuro-electrophysiological testing. Anesthesia was induced with 5 % isoflurane in O_2_ prior to placing the animal in a stereotaxic frame and administering systemic and local (scalp) analgesics. Depth of anesthesia was monitored by respiratory rate and pedal reflex and maintained at a surgical plane with 1.0 - 1.5 % isoflurane during the experiments. The heart rate was measured using a custom pulse oximeter. For the cortical recording experiment, a craniotomy exposed the right whisker sensory cortex (+3 to +6 mm from midline, −5 to 0 mm from bregma) with the dura left intact. Two skull screws were placed for ground (midline occipital) and reference (left frontal). A 10-channel DIW-printed electrode array with 350 µm electrode contacts spaced 500 µm apart was held against the exposed dura with a stereotaxic micromanipulator. The array was connected to an Intan RHS system (Intan Technologies) for recording at 30 kHz with a passband of 1.2 Hz to 7603.8 Hz. After recording spontaneous activity during varied levels of anesthesia, sensory-evoked neural activity was recorded in response to mechanical stimulation of a contralateral whisker. The whisker, trimmed to 15 mm, was placed in a 0.2 mm capillary tube attached to a piezoelectric bender calibrated to deliver a 0.4 mm peak deflection. The stimulus waveform consisted of a 4-ms ramp up, a 4-ms plateau, and a 4-ms ramp down, which was low-pass filtered to avoid ringing. Mechanical stimuli were repeatedly delivered at 0.5 Hz, and the trigger for each mechanical stimulus was recorded. For the cortical stimulation experiment, a craniotomy was performed to expose the right motor cortex (+1 to +4 mm from midline, −3 to +3 mm from bregma) with the dura left intact. A skull screw serving as ground and stimulation return was placed over the cerebellum. A reference screw was placed in the left frontal bone. Another 10-channel DIW-printed electrode array with 350 µm electrode contacts spaced 500 µm apart was again held against the dura; electrical stimuli were delivered to chosen electrodes using the Intan RHS system while recording on other channels. The monopolar stimulation consisted of a 0.2-ms/phase biphasic charge-balanced pulses of variable amplitude delivered in trains of 100 pulses with a 3-ms inter-pulse interval. Trains were repeated every 10 s while the experimenters monitored contralateral evoked hindlimb movement. Video recordings were performed using a camera, which allowed for later analysis of hindlimb deflection amplitudes. At the conclusion of the experiment, the rats were euthanized with an intraperitoneal injection of sodium pentobarbital. These procedures were approved by the Institutional Animal Care and Use Committee of the University of Pennsylvania.

#### Burst Suppression Analysis

To quantify anesthesia-dependent brain state transitions, burst suppression ratio (BSR) was computed from broadband microECoG recordings acquired during controlled modulation of isoflurane anesthesia. Raw signals were first common-average referenced and bandpass filtered (1-200 Hz) to emphasize slow cortical dynamics associated with burst–suppression structure. The analytic signal envelope was obtained using the Hilbert transform, and suppression periods were identified using an amplitude threshold defined relative to the channel-specific baseline envelope distribution. Continuous recordings were segmented into non-overlapping time windows, and BSR was calculated for each window as the fraction of time the signal remained below the suppression threshold. BSR values were then averaged across functional channels to generate a time-resolved estimate of cortical suppression. Heart rate was extracted from the physiological monitor and temporally aligned with the neural recordings for comparison. This analysis enabled visualization of the progressive reduction in burst suppression as anesthesia depth decreased.

#### Whisker Deflection Analysis

To evaluate sensory-evoked cortical activity (whisker deflection), recordings from each channel were time-locked to mechanical deflections of individual contralateral whiskers delivered at 0.5 Hz. Neural data were notch-filtered at 60 Hz and 120 Hz and segmented into peri-stimulus epochs spanning from − 100 ms to +400 ms relative to whisker deflection onset. Trials containing movement or electrical artifacts exceeding a predefined amplitude threshold were excluded. Time-domain evoked potentials were computed by averaging across trials for each channel, individually. To quantify frequency-specific responses, event-related spectral perturbation (ERSP) analysis was performed using short-time Fourier transforms with baseline normalization computed from the pre-stimulus interval (−25 to 0 ms). Spectral power was evaluated across canonical bands, including beta (15-30 Hz), gamma (30-70 Hz), high gamma (70-150 Hz), and multi-unit activity (300-3000 Hz). Spatial maps of evoked power changes were generated across the array to assess somatotopic localization. This analysis revealed spatially focal increases in high-frequency activity following deflection of Whisker A that were absent during Whisker B stimulation, demonstrating channel-specific sensory encoding.

#### Stimulus-Evoked Hindlimb Deflection Analysis

The deflection of the contralateral hindlimb due to cortical stimulation was measured using Kinovea, a motion analysis software. Video recording corresponding to each stimulation condition was loaded into Kinovea, and a coordinate system was established using the markings on the stereotactic assembly. To determine the deflection of the hindlimb due to the stimulation pulses, a single foot-pad was selected and annotated across all videos. Automatic tracking of the annotated foot-pad was performed by Kinovea, and the maximum deflection for each stimulation pulse was recorded.

#### Intraoperative Recording

Intraoperative µECoG recordings with the 128-channel DIW printed electrodes were performed in three patients undergoing neurosurgical resection procedures at the Hospital of the University of Pennsylvania (HUP). All patients provided written informed consent prior to participation in the study and experimental procedures were approved by the University of Pennsylvania Institutional Review Board (protocol number 21-1312). Patients were under propofol anesthesia at the onset of the recordings. Following craniotomy and opening of the dura, the sterilized 126-channel DIW-printed µECoG array was transferred to the sterile surgical field and placed directly onto the exposed cortical surface by the neurosurgeon, with as many electrode contacts as possible positioned within the exposed cortical region. The array was secured in place by clamping the device tail to the surgical drapes. Eight-foot ribbon cables extended beyond the sterile field and interfaced with four 32-channel recording front-ends (Ripple Neuro). Neural signals were acquired at 30 kHz using a Ripple Grapevine electrophysiology acquisition system. Intraoperative neural activity was monitored in real time during approximately 15-minute recording sessions, and spontaneous, epileptiform, and stimulus-evoked cortical activity was recorded for subsequent offline analysis. Following each recording session, the array was removed from the cortical surface.

#### Interictal Epileptiform Discharge (Spike) Rate Analysis

Interictal spikes were detected on each recording channel using a previously validated, automated spike detector after running a hyperparameter search to select parameters for this dataset.^90–93^ We divided each recording into one-minute epochs and excluded any channel-epoch flagged as noisy. For each channel, we counted spikes in every remaining valid epoch, assigned zero to valid epochs without spikes, and calculated the mean, median, and standard deviation of the spike rate (spikes/minute). We then mapped each channel’s mean spike rate onto the electrode array coordinates, excluding channels that had no valid epochs.

#### Evoked Auditory Response Analysis

Analysis of auditory-evoked cortical activity was performed using RAVE, an open-source software platform for the analysis and visualization of intracranial electrophysiological data.^94^ Continuous µECoG recordings were preprocessed and subjected to wavelet-based time-frequency decomposition. Neural activity was segmented into stimulus-locked epochs aligned to individual spoken-word onsets (Audio, *n* = 400 trials) and periods without auditory stimulation (No-Audio, *n* = 400 trials). Spectral power was normalized relative to a pre-stimulus baseline and averaged across trials for each experimental condition. Broadband high-gamma activity (70–150 Hz) was extracted from the time-frequency data to characterize the temporal dynamics and spatial distribution of auditory-evoked cortical responses. Electrode-specific high-gamma responses were mapped onto the physical array geometry to visualize the spatial localization of speech-evoked activity across the superior temporal gyrus.

#### Sleep-Wake Transition Analysis

Neural recordings were downsampled to 5 kHz, and all functional electrode channels were selected for spectral analysis. Signals were notch-filtered at 320 and 420 Hz, common-average referenced, and bandpass-filtered between 2 and 600 Hz using a zero-phase Butterworth filter. Power spectral densities (PSDs) were calculated independently for each electrode across four 20-second recording windows spaced six minutes apart using Welch’s method with a Hann window (8192 samples, 75% overlap). Mean spectral power was calculated within each frequency band (theta: 4-8 Hz; alpha: 8-12 Hz; beta: 12-30 Hz; gamma: 30-70 Hz; high gamma: 70–150 Hz), converted to decibels, and z-score normalized across recording windows independently for each electrode and frequency band. Pairwise comparisons of band power between recording windows were performed using two-sided paired Wilcoxon signed-rank tests with Benjamini–Hochberg false discovery rate correction (α = 0.05).

## ASSOCIATED CONTENT

Supplementary Materials Materials and Methods Figure S1 – S7

Table S1-S2

## DATA AVAILABILITY

The data supporting the findings of this study are available upon reasonable request from the authors.

## AUTHOR CONTRIBUTIONS

S.R.A. and F.V. initiated the project. R.G. assisted in conducting the rodent experiment analysis (burst suppression, stimulus-evoked muscle deflection, PSD). Z.W. supported RAVE analysis of the auditory-evoked stimulus intraoperative experiment. R.D. helped conduct profilometry measurements of traces and contacts printed with the DIW technology. D.H. helped develop sub-steps of the printing process and implement the different printing parameters of the DIW printer. C.A. helped with the analysis of the epileptiform activity monitored during intraoperative experiments. J.M. 3D printed the temperature-resistant autoclave containers used to house the 128-channel DIW-printed electrodes for the OR. S.P. helped collect rheological measurements of the MXene ink. D.J.J. funded the rheological measurements conducted by S.P. E.C. funded the epileptiform spike detection algorithm developed by C.A. A.G.R. helped run the animal studies, performing the craniotomies, maintaining and modulating anesthetic depth, and running cortical recording and stimulation waveforms. H.I.C. performed all of the human neurosurgeries at the University of Pennsylvania, and assisted throughout the process with all things OR-related. D.O. helped develop the human research protocol and assisted S.R.A. in collecting the data during intraoperative experiments. M.S.B. provided additional supervision and technical feedback for the human research aspect of the project. S.R.A. wrote the manuscript with contributions from all other authors. F.V. supervised the project.

## ACKNOWLEDGEMENTS

This work was supported by the National Institutes of Health (R01NS065395 to M.S.B.; T32NS091006 and F30EY037143 to R.D.). We acknowledge Murata Manufacturing Co. Ltd. for providing the Ti_3_C_2_T*_x_* MXene used in the study.

