## Supplementary Materials for "Development of a direct-ink-write bioelectronic fabrication platform enabling high-fidelity cortical recordings from human patients"

**ORCID ID’s:**

| | |
| --- | --- |
| Spencer R. Averbeck - | 0000-0002-8273-0087 |
| Raghav Garg - | 0000-0002-3501-6892 |
| Zhengjia Wang - | 0000-0001-5629-1116 |
| Royce Dong - | 0000-0002-1772-7893 |
| Daryl Hurwitz - | 0009-0003-4286-3517 |
| Carlos Aguila - | 0009-0003-9460-3549 |
| Jakob Michiels - | 0009-0002-1901-4018 |
| Shravan Pradeep - | 0000-0001-7483-2385 |
| Douglas J. Jerolmack - | 0000-0003-4358-6999 |
| Erin Conrad - | 0000-0001-8910-1817 |
| Andrew G. Richardson - | 0000-0002-4752-3867 |
| H. Isaac Chen - | 0000-0002-7431-6046 |
| Denise Oswalt - | 0000-0001-6260-5636 |
| Michael S. Beauchamp - | 0000-0002-7599-9934 |
| Flavia Vitale - | 0000-0001-8644-550X |

### SUPPLEMENTARY FIGURES

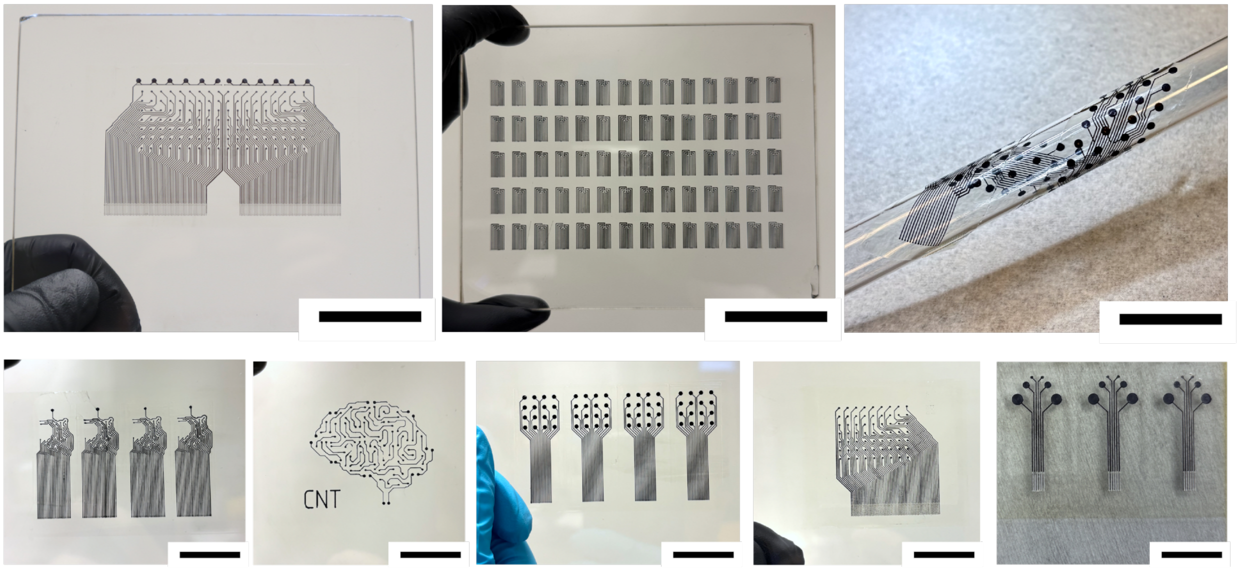


**Figure S1. Versatility and customizability of fully DIW-printed MXene-based devices**. Representative images and schematics demonstrating the adaptability of the DIW fabrication pipeline to produce custom interface layouts and patterns. Devices include variable trace geometries, contact sizes, and array configurations. Scale bars from left to right (*top row*): 35 mm, 35 mm, 20 mm. Scale bars from left to right (*bottom row*): 20 mm, 45 mm, 25 mm, 25 mm, 15 mm.

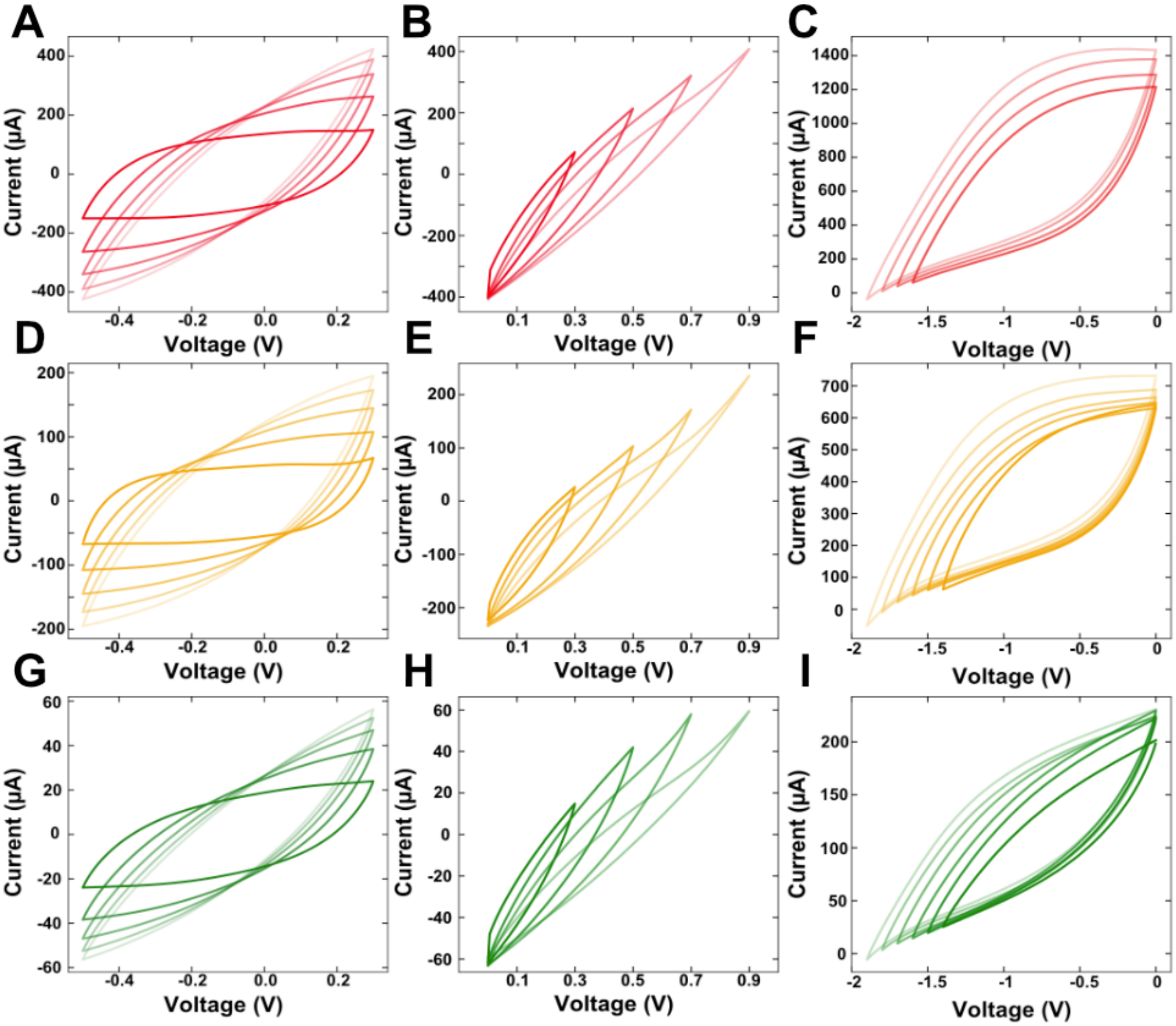


**Figure S2. Cyclic voltammetry measurements at different electrode contact sizes. (A, D, G).** Limited voltage window at increasing scan rates from 100 to 500 mV $s^{-1}$ for **(A)** 2.5 mm, **(D)** 1.5 mm, and **(G)** 0.5 mm electrode contacts. Fastest scan rate in lightest color. **(B, E, H)** Increasing the anodic potential window limit from 0.3 to 0.9 V for **(B)** 2.5 mm, **(E)** 1.5 mm, and **(H)** 0.5 mm electrode contacts. **(C, F, I)** Decreasing cathodic window limit from -1.4 to -1.9 V for **(C)** 2.5 mm, **(F)** 1.5 mm, and **(I)** 0.5 mm electrode contacts. *N = 10 electrodes per panel.*

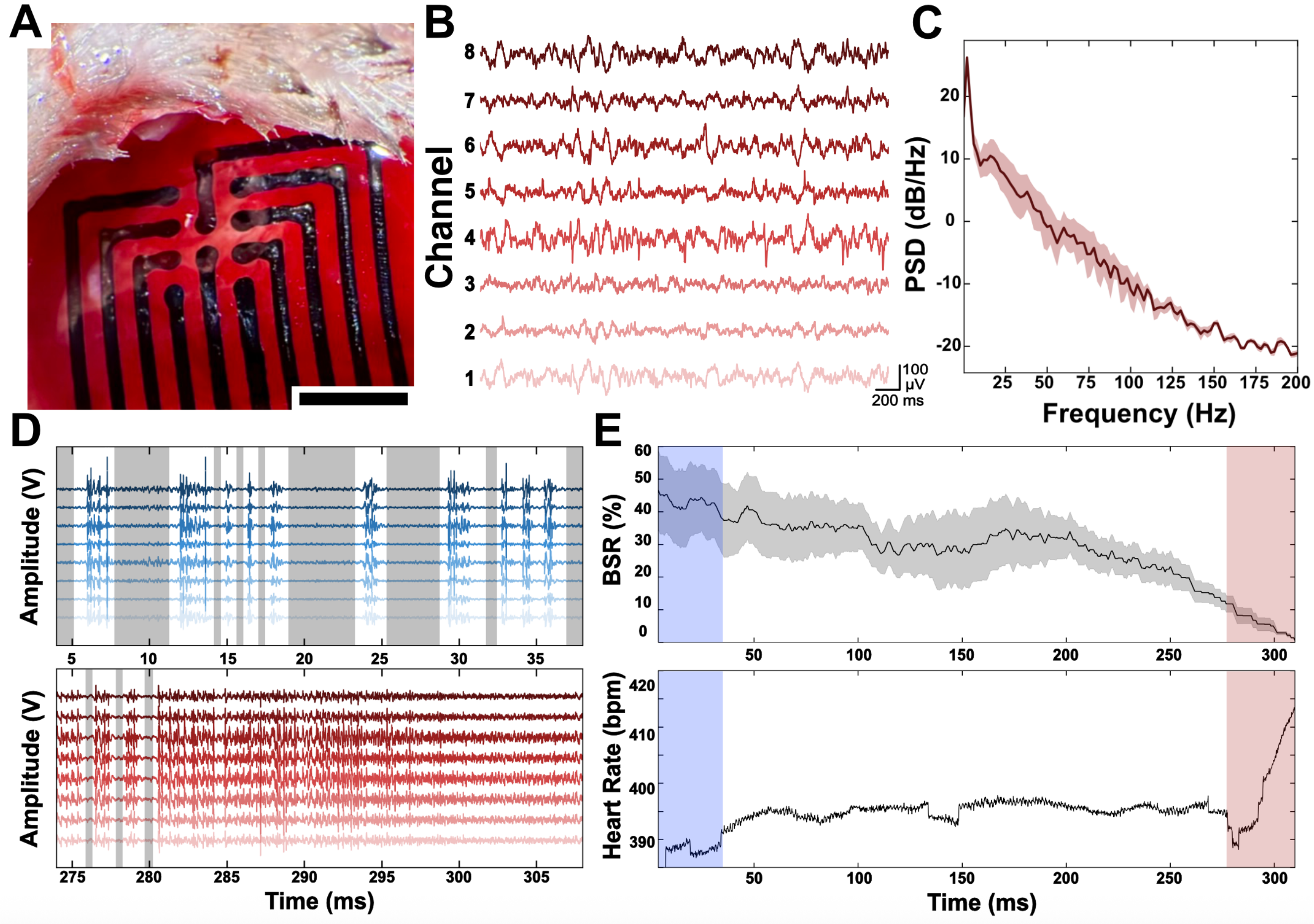


**Figure S3. Cortical recording from an anesthetized rodent during modulation of anesthesia depth.** (A) Optical image of the 10-channel DIW printed array placed on the exposed cortical surface of a rat brain during a recording experiment. **(B)** Raw microECoG traces over a 5-second window. (**C**) Power spectral density (PSD) showing characteristic 1/f response over 1 - 200 Hz frequencies. Solid line: mean across channels. Shaded area: standard deviation. **(D)** MicroECoG activity on all the array channels during high anesthesia (top) and low anesthesia (bottom) states. Note: each voltage trace has an amplitude window of 250 µV **(E)** Burst suppression ratio (BSR, top) and heart rate (bottom) during transition from high to low anesthesia dose. Blue/red shading indicates pre- and post-anesthesia weaning.

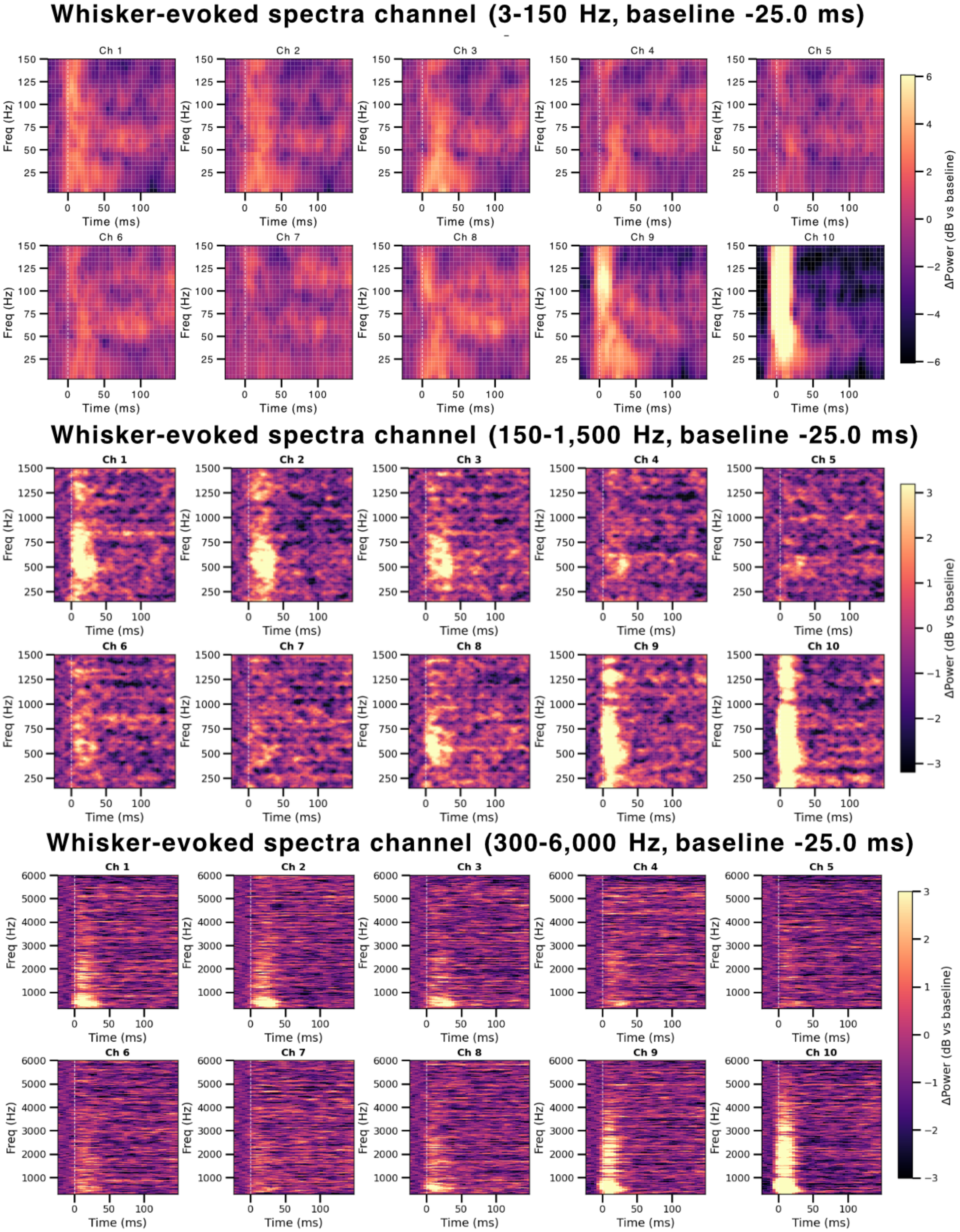


**Figure S4. Cortical spectral responses to whisker stimulation during mechanical whisker deflection. (A-C)** Spectral power across all 10 electrode channels from **(A)** 3 - 150 Hz; **(B)** 150 – 1,500 Hz; **(C)** 300 – 6,000 Hz. Each channel is averaged across 40 stimulation trials and normalized (within-channel) to the baseline spectral power 25 ms before whisker deflection. Stimulus onset is shown as a white dashed line at t= 0 seconds.

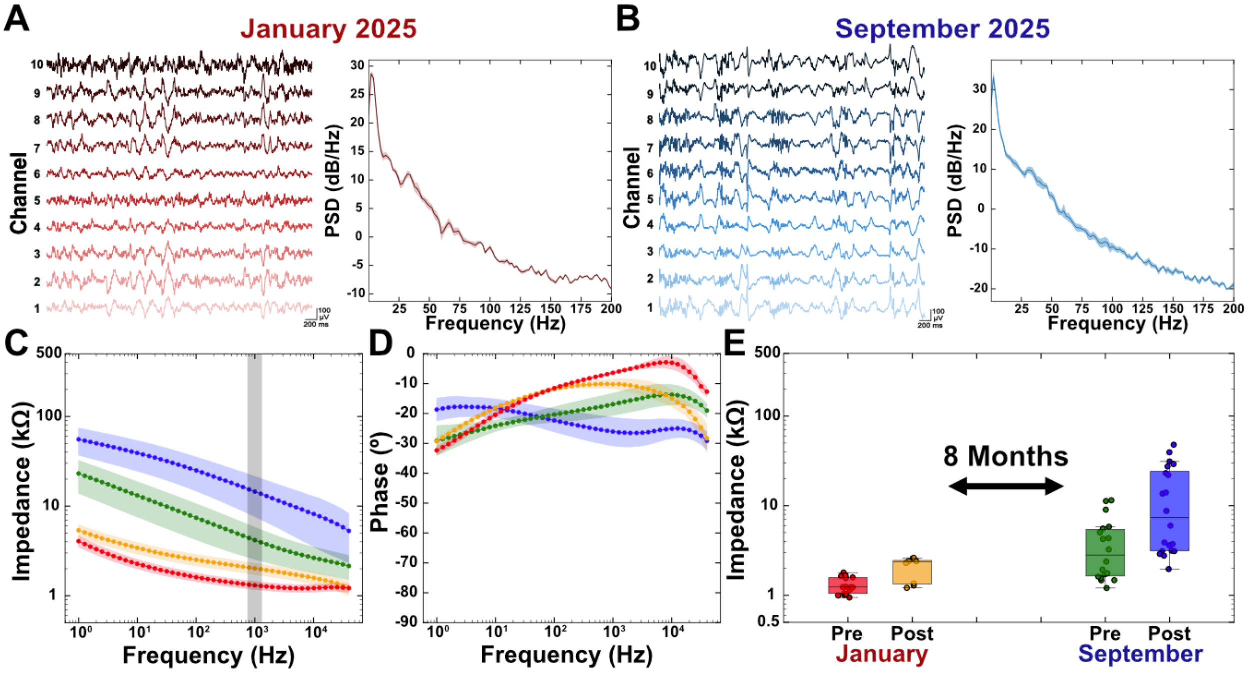


**Figure S5. Shelf-life stability and reusability of DIW printed MXene microelectrodes over 8 months period.** **(A)** *Left:* raw cortical traces over a 5-second window from the January experiment. *Right:* power spectral density (PSD) plot showing characteristic 1/f neural signal behavior across frequencies (1 - 200 Hz). Trace: mean across channels. Shaded area: deviation. **(B)** *Left:* raw cortical traces over a 5-second window from the September experiment. *Right:* power spectral density (PSD) plot showing characteristic 1/f neural signal behavior across frequencies (1 - 200 Hz). Trace: mean across channels. Shaded area: deviation. **(C)** Impedance magnitude versus frequency (1 - 100 kHz) for four conditions: Pre experiment (*red*), Post experiment (*orange*), Pre experiment, 8 months later (*green*), Post experiment, 8 months later (*blue*). **(D)** Phase versus frequency (1 Hz - 100 kHz) for four conditions: Pre experiment (*red*), Post experiment (*orange*), Pre experiment 8 months later (*green*), Post experiment 8 months later (*blue*). **(E)** 1 kHz impedance magnitude plotted for each of the four conditions.

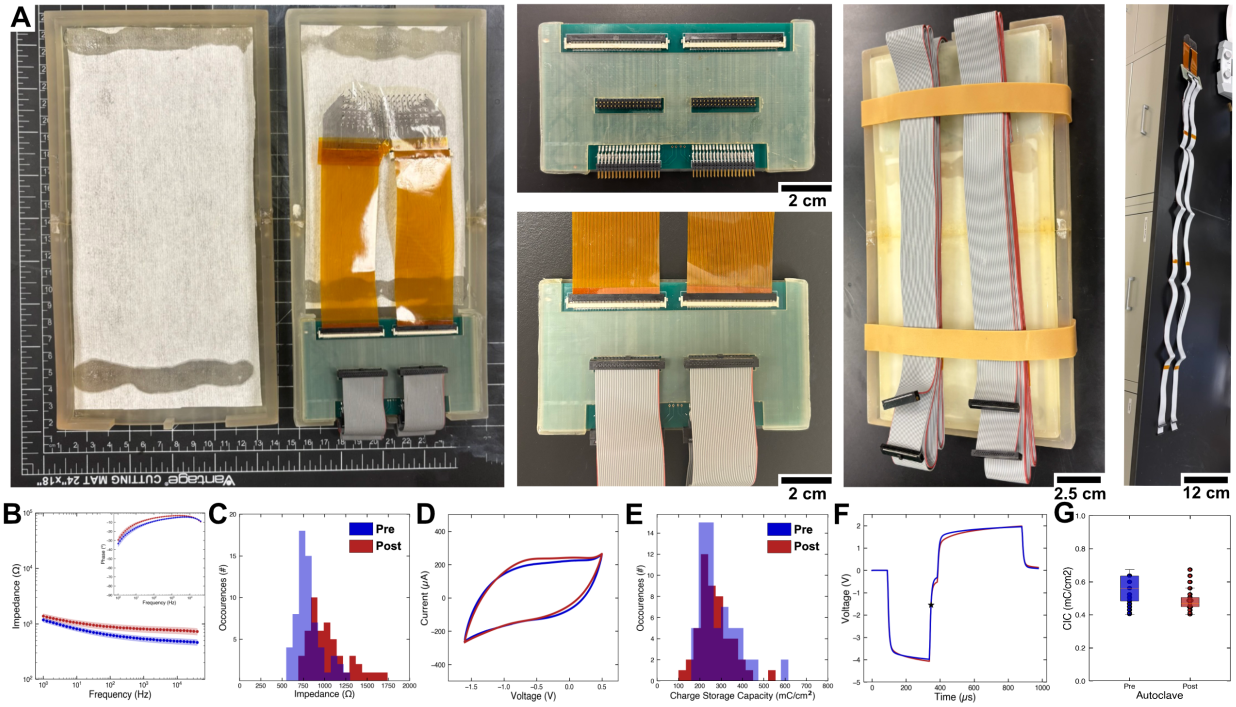


**Figure S6. Sterilization packaging and device performance before and after autoclave sterilization.** **(A)** High-temperature (134 °C) steam autoclave sterilization packaging and device connectorization. From left to right: High-temperature resin custom containers for device and adapter PCB capable; passive PCB connectorization between device and backend processor; packaged “sterilization-ready” device, fully connected; and a six-foot ribbon cable used to increase the distance between the sterile field and the wired processor. **(B)** Average pre- and post-autoclave impedance spectra for a 500 µm-diameter electrode. *n = 64 contacts*. Inset: broadband phase response. **(C)** Histogram of 1 kHz impedance values before and after autoclave across the full array. **(D)** Average CV curves before and after autoclave, showing preservation of electrochemical behavior. *n = 64 electrode contacts.* **(E)** Histogram of CSCc values before and after autoclave. **(F)** Average voltage transient waveforms before and after autoclave sterilization. **(G)** Cathodic charge injection capacity (CICc) values before and after autoclave treatment, showing minimal degradation.

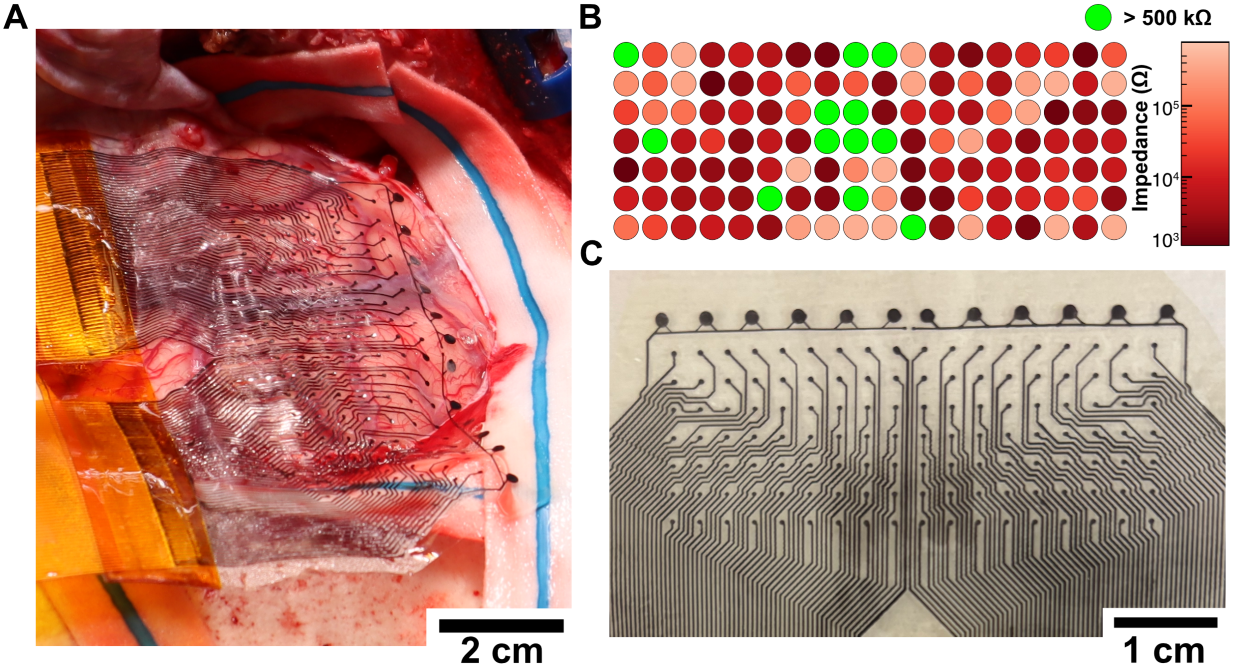



**Figure S7. Post-intraoperative device performance**. **(A)** Device deployed intraoperatively in the operating room, with the array positioned over the temporal cortex of a human patient. **(B)** 1 kHz impedance magnitude map spatially registered to the 126-channel electrode array collected 3 months after use with POR007. Channels with impedance >500 kΩ are colored lime green. **(C)**. Optical image of 126-channel DIW-printed MXene electrode after the intraoperative experiment.

**Table S1: Effects of printing parameters on 20 mm trace geometrical and electrical properties.**

| Condition | | Trace Height (μm) | Trace Width (μm) | Trace Resistance (Ω) |
|---|---|---|---|---|
| **Layers Printed** | **1** | 2.6 ± 0.41 | 228.27 ± 21.05 | 181.37 ± 33.01 |
| | **2** | 3.98 ± 0.71 | 216.86 ± 29.16 | 124.37 ± 35.87 |
| | **3** | 5.23 ± 0.64 | 232.74 ± 23.33 | 79.64 ± 17.2 |
| | **4** | 6.85 ± 0.93 | 247.14 ± 33.76 | 61.56 ± 13.62 |
| **Print Speed (mm / s)** | **200** | 7.3 ± 1.17 | 342.21 ± 30.18 | 68.17 ± 37.29 |
| | **400** | 5.65 ± 0.86 | 255.46 ± 49.16 | 108.6 ± 58.36 |
| | **600** | 4.64 ± 0.66 | 223.25 ± 42.53 | 127.3 ± 54.15 |
| | **800** | 3.62 ± 0.52 | 190.06 ± 21.06 | 160.27 ± 57.64 |
| **Needle Gauge** | **27** | 2.82 ± 0.47 | 356.45 ± 30.98 | 63.6 ± 23.85 |
| | **30** | 4.07 ± 0.59 | 298.13 ± 30.72 | 101.04 ± 43.06 |
| | **32** | 2.81 ± 0.91 | 217.18 ± 15.37 | 124.11 ± 25.56 |
| | **34** | 3.29 ± 0.57 | 172.92 ± 30.31 | 170.39 ± 33.73 |

**Table S2. Electrical properties at varying ink concentration.**

| Ink Concentration | Conductivity (S $cm^{-1}$) | Resistance for different trace lengths | | | | |
|---|---|---|---|---|---|---|
| | | **1 cm (Ω)** | **1.5 cm (Ω)** | **2 cm (Ω)** | **2.5 cm (Ω)** | **3 cm (Ω)** |
| **35 mg $mL^{-1}$** | 2420 ± 238 | 59.1 ± 6.9 | 89.2 ± 14.5 | 125.2 ± 19.8 | 150.3 ± 24.9 | 193.5 ± 19.2 |
| **40 mg $mL^{-1}$** | 3254 ± 401 | 34.7 ± 15.7 | 55.9 ± 13.3 | 80.5 ± 9.0 | 103.3 ± 11.9 | 124.0 ± 12.0 |
| **42 mg $mL^{-1}$** | 3904 ± 460 | 20.8 ± 8.6 | 36.8 ± 12.9 | 52.9 ± 14.2 | 72.2 ± 20.1 | 94.8 ± 16.7 |
